# pH sensing immune circuitry confers tolerance of systemic inflammation

**DOI:** 10.64898/2026.12.09.772707

**Authors:** Stephanie Hajjar, Jiarui Che, Cathleen Krabak, Shuang Yu, Diana Leung, Joshua De Souza Casal, Zhe Zhong, Diya M Anand, Marija Jankovic, Jingxuan Li, Veronica Hsu, Bin Bao, Elizabeth Kopp, Cuiling Zhang, Xia Chen, Jose Ordovas-Montanes, Evanna L Mills, Scott Snapper, Ruslan Medzhitov, Xu Zhou

## Abstract

Inflammation is both essential for host defense and a threat to tissue integrity. How the immune system senses tissue state to calibrate this trade-off remains unclear. We identified that the proton-sensing GPR65 promoted survival during systemic infection without compromising pathogen control. During systemic inflammation, GPR65 deficiency led to aggravated acidosis and increased mortality, driven by excessive interleukin-17A production regulated by a macrophage-γδT cell circuit. In macrophages, GPR65 coupled extracellular acidification to rapid IL-10 induction, thereby limiting pro-inflammatory cytokines IL-1β and IL-23. In γδT cells, GPR65 independently raised the threshold for cytokine activation and restrained mTOR-dependent translation. Thus, GPR65 coordinated a macrophage-γδT cell circuit to calibrate inflammatory response with tissue physiology. We proposed that acidosis is not merely a consequence of inflammation, but an environmental checkpoint for disease tolerance.

## Introduction

Inflammation is essential for host defense. However, it presents an inherent tradeoff: insufficient responses compromise pathogen control and tissue repair, whereas excessive or prolonged inflammation causes collateral tissue damage (*1*). Therefore, effective host protection requires optimized balance between antimicrobial resistance that limits pathogen burden, and disease tolerance that limits the adverse effects of infection and the host response at a given pathogen burden. These complementary requirements mandate the immune system to calibrate the appropriate type, magnitude and duration of the response to both the demand and the consequence of inflammation (*2*).

Immune cells initiate defense programs by integrating microbial, damage-associated and contextual signals (*3*, *4*). Once activated, these programs engage negative-feedback mechanisms that constrain the intensity and duration of the response (*5*, *6*), including signaling inhibitors (e.g. IκBα, A20, SOCS, DUSP1) (*7–11*), transcriptional repressors (e.g. ATF3) (*12*) and anti-inflammatory cytokines and mediators (e.g. IL-10) (*13*). Many such mechanisms are embedded within the transcriptional program of an inflammatory response, directly coupling immune activation to its restraint – forming a regulatory loop that adjusts the response to the nature of the threat. However, the physiological consequences of inflammation also depend on the condition of the affected tissue, including its physiochemical environment, metabolic demands, and perfusion (*14*, *15*). Signals arising from these conditions could provide additional regulatory inputs that adjust inflammatory responses as their consequences.

Extracellular pH is a candidate signal linking tissue physiology to immune regulation. Increased metabolic activity, local hypoxia, and impaired perfusion can lower interstitial pH at sites of infection and injury; during severe systemic inflammation, these changes can manifest as systemic acidosis (*16–18*). Mammalian cells detect extracellular acidification through several classes of sensors, including proton-sensing G protein-coupled receptors (GPR4, GPR65, GPR68), acid-sensing ion channels (ASIC1, ASIC2, ASIC3, ASIC4) and TRPV1 (*19*). Among them, GPR65 has a prominent expression in immune cells and responds to pH changes within the pathophysiological range (pH 7.0-7.4) (*20*). GWAS studies have linked GPR65 variants to inflammatory disorders, including inflammatory bowel disease, multiple sclerosis, asthma, and eczema (*21–25*). Its deficiency in mice leads to increased susceptibility to gastric infections, lung injury and atopic dermatitis, as well as reduced severity of mouse models of multiple sclerosis (*23*, *26–29*). Together, these observations suggest that GPR65 is an important regulator of inflammatory responses. However, it is not understood whether pH-sensing via GPR65 enables immune cells to coordinate host defense and protection against inflammatory pathology.

We investigated whether pH serves as a cue that calibrates inflammatory response to tissue pathology in host defense against pathogens. We found that GPR65 deficiency increased mortality during systemic infection and inflammation despite comparable bacterial burdens, supporting a role in disease tolerance. Mechanistically, GPR65 acts through an innate inflammatory circuitry connecting macrophages and γδ T cells to control IL-17A. In macrophages, GPR65 coupled extracellular acidification to accelerated IL-10 production, thereby limiting the induction of IL-1β and IL-23; in γδT cells, it raises the threshold for cytokine-driven activation. Loss of GPR65 results in progressive acidosis, persistent hypothermia, and impaired survival. These findings identify GPR65-dependent regulation as a mechanism of host protection in systemic inflammation and establish an environmentally coupled immune circuit that helps coordinate inflammatory defense with tolerance of its physiological consequences.

### GPR65 regulates systemic inflammatory responses during host defense

To investigate the role of GPR65 in host defense (Fig. 1A), we challenged WT and *Gpr65^-/-^* mice with *Listeria monocytogenes* (intravenously, *i.v.*), influenza (intranasally, *i.n.*) or *Legionella pneumophila* (*i.n.*). *Gpr65^-/-^* mice exhibited markedly increased mortality following systemic *Listeria* infection (Fig. 1B-C), while displaying susceptibility and weight loss comparable to WT following influenza or *Legionella* infection (Fig. S1A-D). These findings suggested that GPR65 may play a stronger role in systemic infections (*28*, *30*). Increased mortality during infection can arise from either impaired pathogen control (“resistance”) or an inability to tolerate the host response to pathogens (”tolerance”) (Fig. 1D) (*31–33*). To distinguish between these possibilities, we quantified *Listeria* burden 3 days post-infection, before the onset of moribundity. WT and *Gpr65^-/-^* mice exhibited comparable bacterial burdens in both spleen and liver tissues (Fig. 1E). Similar bacterial burdens were observed following infection with a *ΔLLO* mutant strain of *L. monocytogenes*, which lacks the pore-forming toxin Listeriolysin O required for cytosolic invasion and intracellular proliferation (*34*) (Fig. 1F). Moreover, WT and *Gpr65^-/-^* bone marrow-derived macrophages (BMDMs) displayed comparable control of bacteria *in vitro* (Fig. S1E-F). Together, these findings suggest that GPR65 is dispensable for antimicrobial resistance to *L. monocytogenes* but may be required for disease tolerance during systemic infection.

**Figure 1.**
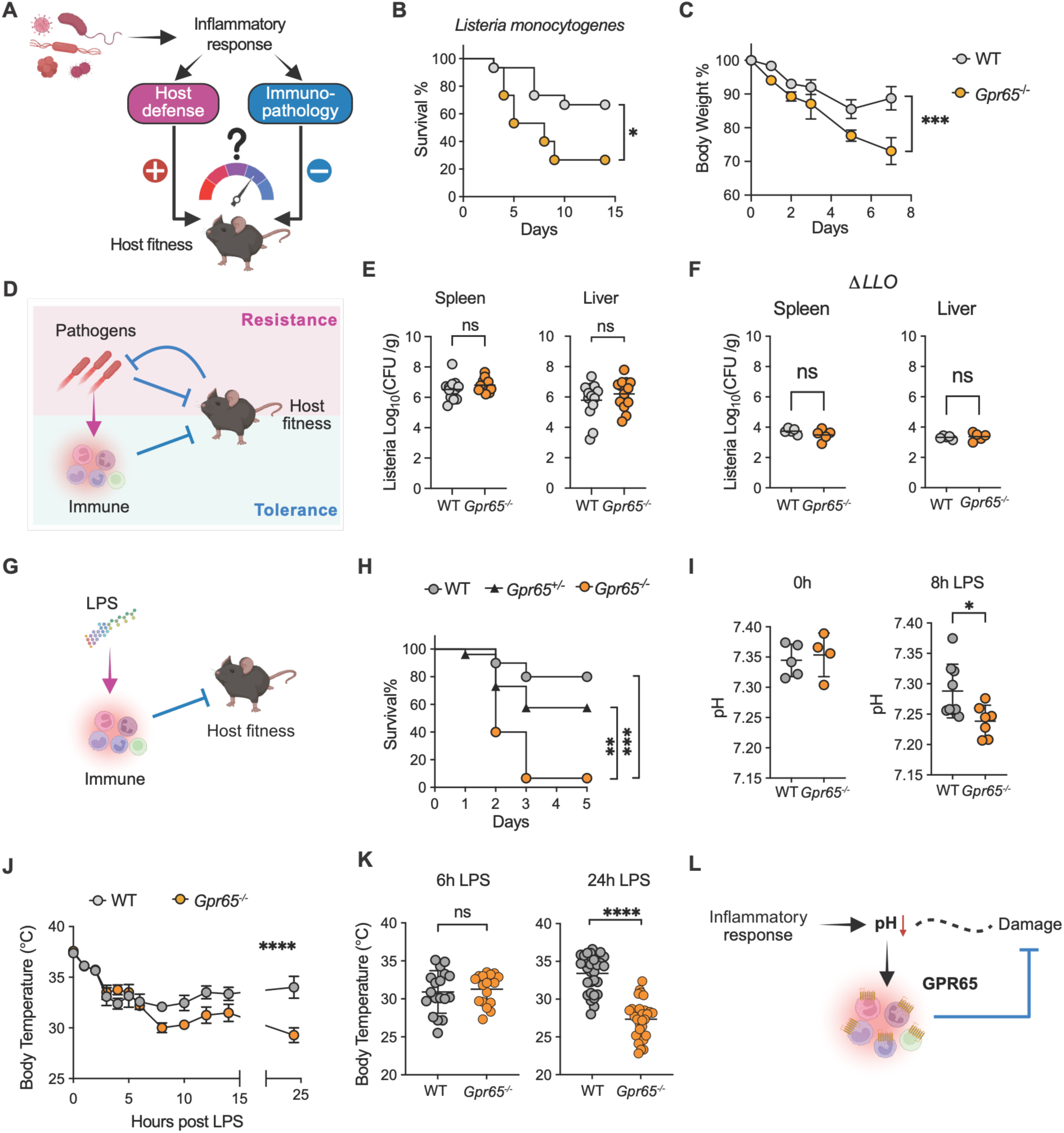
GPR65 regulates tolerance to systemic infections. (A) An illustration of environment-dependent feedback in immune regulation. (B) Animal survival and (C) body weight of WT (n=15) and *Gpr65^-/-^* (n=15) mice infected with *Listeria monocytogenes* at LD50 dose (4 ×10^4^ CFU, i.v.). (D) A diagram of resistance and tolerance mechanisms for host fitness during an infection. (E) CFU of WT *L. monocytogenes* in spleen and liver of WT (n=13) and *Gpr65^-/-^* (n=14) mice, 3 days post infection (dpi). (F) CFU of *ΔLLO L. monocytogenes* in spleen and liver of WT (n=5) and *Gpr65^-/-^* (n=5) mice at 24 hours post infection. (G) A diagram of LPS-induced sepsis. (H) Survival of WT (n=10), *Gpr65^+/-^*(n=26) *and Gpr65^-/-^* (n=15) littermates to LPS-induced sepsis (10 mg/Kg; i.p.). (I) Blood pH of WT and *Gpr65^-/-^* mice at baseline (n=4-5) and 8 hours post-LPS (n=7-8). (J) Body temperature of WT (n=8) and *Gpr65^-/-^* (n=8) mice during LPS-induced sepsis over the course of 24 hours and (K) Body temperature of WT (n=18) and *Gpr65^-/-^* (n=29) at 6 and 24 hours post-LPS. (L) A diagram of GPR65-dependent pH-sensing in systemic inflammation. Data are presented as ± SEM. * p<0.05, ** p<0.01, *** p<0.005 **** p<0.0005

To investigate whether GPR65 instead regulates disease tolerance, we employed an LPS-induced model of systemic inflammation triggered by intraperitoneal injection (i.p.) of *E. coli* lipopolysaccharide (LPS; O55:B5) (Fig. 1G). At an LPS dose from which ∼80% of WT littermates recovered, *Gpr65^-/-^* mice approached complete mortality, while heterozygous littermates exhibited an intermediate phenotype (Fig. 1H), suggesting a gene dosage-dependent protective role for GPR65 during systemic inflammation. Because systemic inflammation is accompanied by acidosis, we next asked whether inflammatory acidification engages GPR65 *in vivo*. WT mice developed a modest decrease in blood pH following LPS challenge (Fig. S2A), reaching a range that closely matches the reported pH sensitivity of GPR65. Although *Gpr65^-/-^* mice exhibited normal acid-base homeostasis at baseline (Fig. S2B), they developed significantly more severe acidosis following LPS challenge (Fig. 1I), despite an elevated respiratory rate (Fig. S2C-F). These findings identify GPR65 as a physiological pH sensor that regulates systemic acidification during inflammatory stress.

Severe systemic inflammatory responses trigger hypothermia (*35*). WT and *Gpr65^-/-^* mice developed similar hypothermia during the first 8 hours after LPS; however, unlike WT, *Gpr65^-/-^* mice failed to recover body temperature by 24 hours (Fig. 1J-K), with the difference coinciding temporally with worsening acidosis. In contrast, deficiency of GPR68, another proton sensing GPCR expressed in selective immune populations, did not alter susceptibility to LPS-induced systemic inflammation (Fig. S3 A-B). Because GPR65 is expressed in the hematopoietic system and subsets of dorsal root ganglion and vagal sensory neurons (*16*, *36*), we generated bone marrow chimera to define the relevant cellular compartment mediating protection. Transfer of *Gpr65^-/-^* bone marrow into WT recipients was sufficient to increase mortality following LPS (Fig. S4A-B), exacerbate hypothermia, and impair control of blood acidosis (Fig. S4C-D). These findings demonstrate that hematopoietic GPR65 is crucial for maintaining physiological pH homeostasis and promoting tolerance during systemic inflammation (Fig. 1L).

### GPR65 regulates γδT cell derived IL-17A

*Gpr65^-/-^* mice exhibited normal immune composition at homeostasis (Fig. S5-6) consistent with previous reports (*29*, *37*, *38*). To identify the key inflammatory mediators responsible for the enhanced susceptibility, we quantified circulating cytokines after the LPS challenge. Whereas TNF, IL-6, and IFN-γ were induced with similar kinetics and magnitude in WT and *Gpr65^-/-^* mice, IL-17A was selectively elevated in *Gpr65^-/-^* mice within two hours and remained elevated throughout the inflammatory response (Fig. 2A; Fig. S7A). This selective increase suggested that dysregulated IL-17A production underlies the loss of disease tolerance. To determine whether IL-17A contributes to disease severity, we administered recombinant IL-17A (i.v) to WT mice at 6 hours after LPS, corresponding to the onset of robust IL-17A induction in *Gpr65^-/-^* mice. Exogenous IL-17A was sufficient to exacerbate mortality (Fig. 2B) and sustain hypothermia in WT (Fig. 2C). In contrast, recombinant IFN-γ did not alter survival (Fig. S7B). Conversely, IL-17A neutralization significantly improved survival in *Gpr65^-/-^* mice (Fig. 2D). These data established GPR65-dependent IL-17A production as a key mediator associated with inflammation-induced mortality.

**Figure 2.**
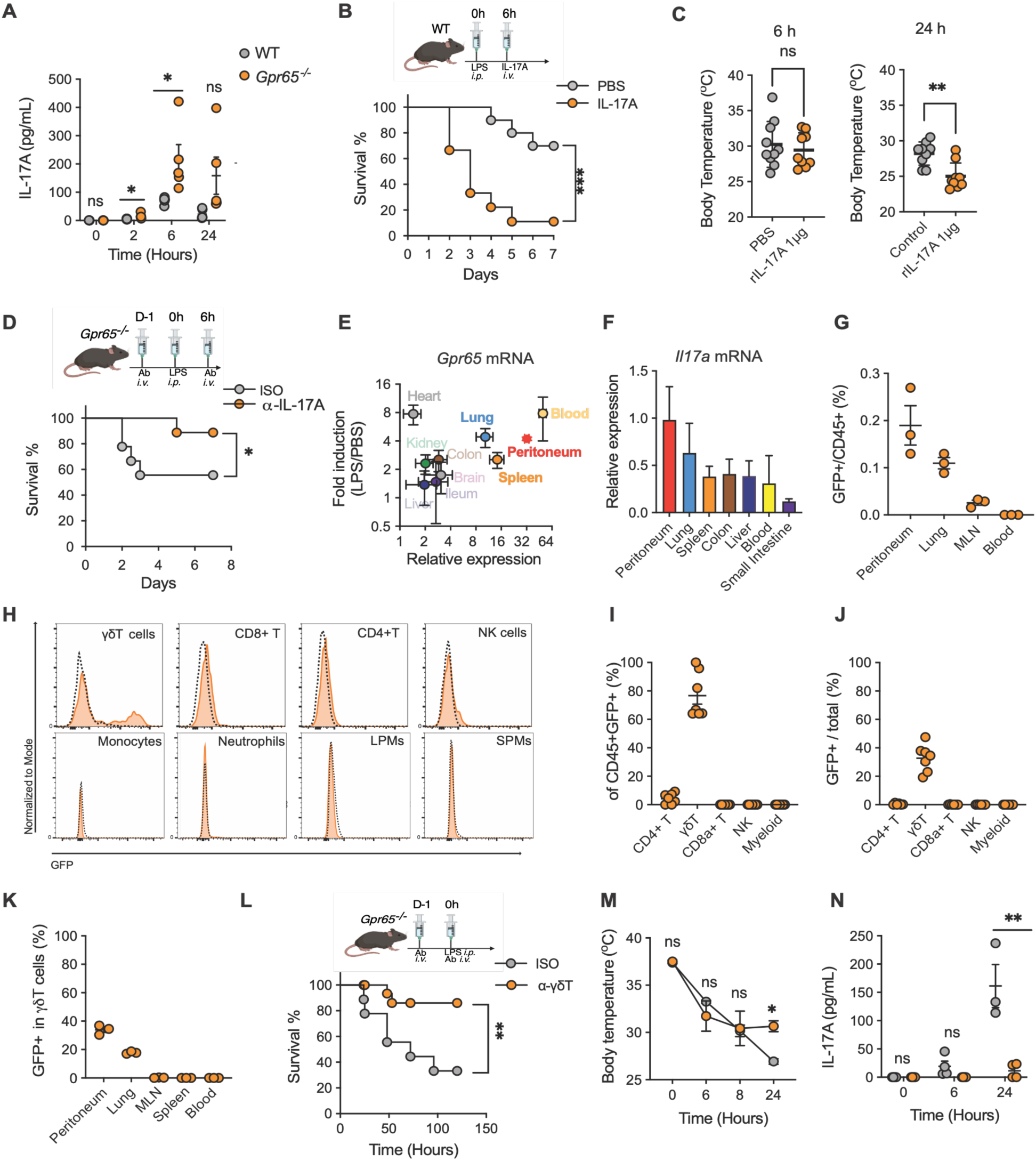
γδ T cells derived IL-17 enhances sepsis lethality in *Gpr65^-/-^* mice. (A) Serum IL-17A in WT and *Gpr65^-/-^* mice treated with LPS 10 mg/Kg i.p. (n=5). (B) Animal survival and (C) body temperature of WT mice treated with LPS (10 mg/Kg i.p.) +/- rIL-17A at indicated time (1μg/mouse) (n=9-10). (D) Survival of *Gpr65^-/-^* mice treated with LPS (10 mg/Kg i.p.) and α-IL-17A blocking antibody or Isotype control at the indicated time (200 μg/dose/mouse, i.v., n=9-10). (E) *Gpr65* mRNA expression in various tissues, 6 hours post-LPS (10-12.5 mg/Kg i.p. n=3-5). (F) *Il17a* mRNA expression in various tissues in WT mice, 6 hours post-LPS (12.5 mg/Kg i.p.; n=3). (G) GFP+ fraction of CD45+ cells in *Il17a^ires-gfp^ Gpr65^-/-^* mice (n=3), 6 hours post-LPS (15 mg/Kg i.p.). (H) Flow cytometry analysis of GFP signals in the peritoneum of *Il17a^ires-gfp^ Gpr65^-/-^* mice injected with LPS (15 mg/Kg i.p.; n=3) or PBS (dashed histogram) for 6 hours. (I) Proportion of each cell type in GFP-expressing CD45^+^ peritoneal cells. (J) Proportion of each GFP-expressing cell type in peritoneum and, (K) Proportion of GFP-expressing γδT cells in tissues of *Il17a^ires-gfp^ Gpr65^-/-^* mice (n=3), 6 hours post-LPS (12.5 mg/Kg i.p.). (L) Animal survival, (M) Body temperature, and (N) Serum IL-17A of *Gpr65^-/-^* mice treated with LPS (12.5 mg/Kg, i.p.) and α-TCRγδ antibody (500 μg) or isotype controls. Data are presented as ± SEM. * p<0.05, ** p<0.01, *** p<0.005. **** p<0.0005

IL-17A can be produced by Th17, γδT cells, ILCs and NKT cells residing within various tissues (*39*, *40*). We found that *Gpr65* expression was induced by LPS in the blood, peritoneum, lung and spleen (Fig. 2E), while *Il17a* expression was most prominent in the peritoneum and lung after LPS challenge (Fig. 2F). To identify the cellular source of IL-17A, we crossed *Il17a^Ires-GFP^* reporter mice with *Gpr65^-/-^* mice. Following the LPS challenge, we found robust GFP signals in the peritoneum and lung (Fig. 2G), with elevated IL-17A in *Gpr65^-/-^* mice (Fig. S8 A). In both peritoneum and lung, γδT cells constituted the dominant IL-17A-producing population (Fig. 2H-J; Fig. S8B), with 20-40% γδT cells expressing IL-17A following LPS (Fig. 2K). To determine whether γδT cells drive disease susceptibility, we depleted γδT cells using anti-TCRγ/δ antibodies before LPS challenge. γδT cell depletion improved survival (Fig. 2L) ameliorated hypothermia (Fig. 2M) and abolished IL-17A production in *Gpr65^-/-^ mice* (Fig. 2N). Together, these findings identify γδT cell-derived IL-17A as the key driver of inflammatory pathology in the absence of GPR65. Consistent with the role of IL-17A in neutrophil recruitment (*41*, *42*), we observed a significant increase in peritoneal neutrophils in *Gpr65^-/-^* mice at 6 hours post LPS, coupled with IL-17A induction (Fig. S5-6).

### GPR65-dependent macrophage-γδT cell circuit regulates IL-17A

We next examined how GPR65 deficiency promotes dysregulated IL-17A in γδT cells. We observed that LPS-stimulation in total peritoneal cells *in vitro* could recapitulate GPR65-dependent IL-17A production in γδT cells, whereas purified peritoneal γδT cells could not respond to LPS (Fig. 3A). Separation of peritoneal exudates into adherent (primarily macrophages) and non-adherent (including γδT cells) fractions abolished IL-17A induction (Fig. S9A), while conditioned media from the adherent fraction of WT and *Gpr65^-/-^* mice was sufficient to differentially induce IL-17A (Fig. S9B), indicating that GPR65-dependent immune crosstalk drives differential γδT cell response. We thus profiled inflammatory mediators in the peritoneum following LPS challenge. Cytokines known to promote IL-17A response (IL-1β and IL-6), and several pro-inflammatory cytokines and chemokines (IL-1α, TNF α, IL-27, MIP, RANTES) were significantly elevated in *Gpr65^-/-^* mice 6 hours after LPS in peritoneal lavage (Fig. 3B; Fig. S10), while IL-23A was significantly increased at 2 hours (Fig. S11).

**Figure 3.**
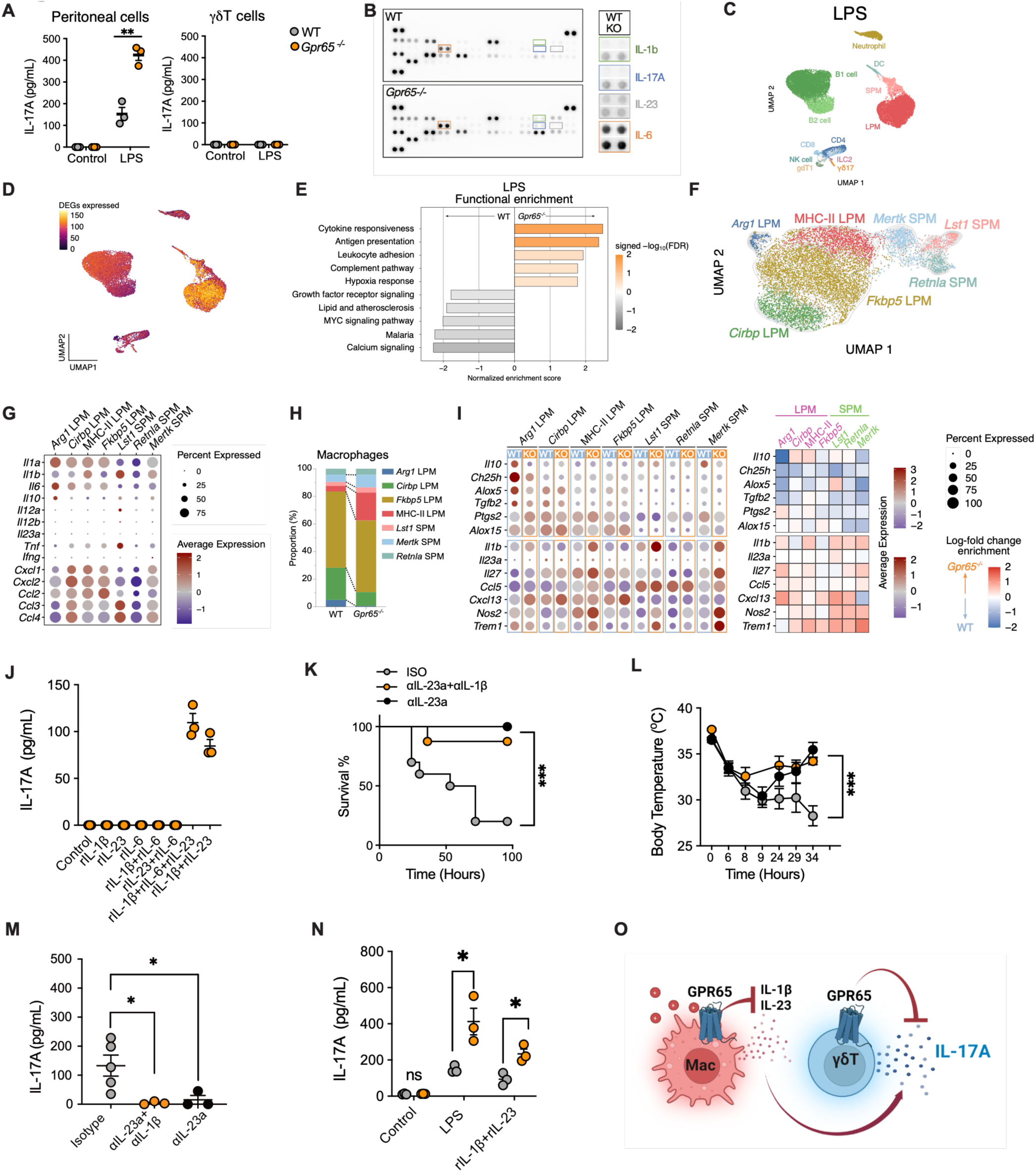
IL-17A is regulated by GPR65-dependent macrophage-γδT innate circuitry. (A) Supernatant IL-17A of *in vitro* stimulated total peritoneal exudates (100,000 cells) or sorted peritoneal γδT cells (10,000 cells) from WT and *Gpr65^-/-^* mice, 24 hours post-LPS (1 μg/mL). (n=3; each replicate is pooled from 2-3 mice). (B) Cytokine array analysis of peritoneal lavage 6 hours post-LPS challenge (12.5 mg/Kg i.p.) in WT and *Gpr65^-/-^* mice. Data represent the pool of one experiment (n=3). (C) ScRNA-seq analysis of peritoneal cells 6 hours post-LPS (12.5 mg/Kg, i.p., n=3 per genotype per condition). (D) ScRNA-seq UMAP analysis of DEGs in peritoneal cells 6 hours post-LPS challenge. (E) Functional enrichment analysis of DEGs in peritoneal macrophages 6 hours post-LPS challenge. (F) ScRNA-Seq UMAP analysis of peritoneal macrophage subsets post-LPS challenge. (G) Dot plot of selected inflammatory genes across macrophage subsets 6 hours post-LPS challenge. (H) Bar graphs of macrophage subset proportions post-LPS challenge. (I) ScRNA-seq dot plot and heatmap for fold change of select genes in peritoneal macrophage subsets 6 hours post-LPS challenge. (J) Supernatant IL-17A measured *in vitro* at 24 hours post-cytokine stimulation with total *Gpr65^-/-^* peritoneal cells (n=3; each replicate is pooled from 2-3 mice). (K) Survival (n=8-10), (L) body temperature, and (M) serum IL-17A at 6 hours of *Gpr65^-/-^* mice treated with LPS (12.5-15 mg/Kg, i.p.), αIL-23A/αIL-1β, αIL-23A neutralizing antibodies, or isotope controls (200μg/ mouse, i.p.) at day 0. (N) supernatant IL-17A measured *in vitro* at 24 hours post-stimulation with LPS (1 μg/mL) or rIL-1β+rIL-23 (10 ng/mL) from WT and *Gpr65^-/-^* peritoneal cells (n=3; each replicate is pooled from 2-3 mice). (O) A diagram of the GPR65-dependent macrophage-γδT innate circuitry. Data are presented as ± SEM. * p<0.05, ** p<0.01, *** p<0.005

To define how GPR65 remodels inflammatory circuits, we performed single-cell RNA sequencing of peritoneal immune cells before and after LPS challenge (52,945 cells) (Fig. 3C; Fig. S12A-B). Immune cell composition remained largely unchanged between WT and *Gpr65^-/-^* mice (Fig. S12C-G). Instead, macrophages exhibited the most extensive transcriptional remodeling following LPS (Fig. 3D), identifying them as the principal cellular target of GPR65-dependent regulation. Differential gene expression analysis revealed that *Gpr65^-/-^* macrophages were enriched for cytokine responsiveness, T cell activation and hypoxic response after LPS (Fig. 3E). Peritoneal macrophages are heterogeneous; they comprise embryonic-derived large peritoneal macrophages (LPM) and small peritoneal macrophages (SPM) derived from circulating monocytes (*43*, *44*). We further defined macrophage transcriptional states to understand their differential response to LPS. LPMs contain 4 clusters: *Arg1*^+^ (*Arg1, Cdk6*), MHC-II^high^ (*H2-Ab1, H2-Eb1*), *Fkbp5*^high^ (*Fkbp5, Gprc5b, Plekhg1*), *Cirbp*+ (*Cirbp, Zc3h6, Ccdc122*), while SPMs contain 3 clusters: *Lst1*^+^ (*Lst1, Ccr2, Sirpb1b*), *Retnla*^+^ (*Retnla, Mrc1, Vdr*), and *Mertk*^high^ (*Mertk, Fst, F7*) (Fig. 3F, Fig. S13 A). These macrophage states are differentially enriched for genes associated with different immune and metabolic functions (Fig. S13C). In particular, *Arg1*⁺ LPMs preferentially expressed *Il10*, while MHC-II^high^ LPMs and *Lst1*⁺ SPMs strongly expressed *Il1β* (Fig. 3G). Notably, Arg1⁺ LPMs were markedly reduced in *Gpr65^-/-^* mice, accompanied by an expansion of MHC-II LPMs and Mertk^high^ SPMs (Fig. 3H). To test whether such differences exist at homeostasis, we projected macrophage inflammatory states to the homeostatic population using state-specific marker genes that are agnostic to LPS, resulting in 6 out of 7 clusters except for Mertk^high^ SPMs (Fig. S13 B). Notably, more Arg1^+^ LPMs appeared in *Gpr65^-/-^* mice (Fig. S13 D-E), suggesting that reduced abundance of *Arg1*^+^LPMs after LPS likely represents a GPR65-dependent response state. Across all macrophage states, diffusion analyses revealed that WT and *Gpr65^-/-^* macrophages were comparable at homeostasis and diverged after LPS (Fig S13F), driven by a shift from pro-wound healing phenotype in WT to pro-inflammatory response in *Gpr65^-/-^* (Fig S13G). For instance, several *Gpr65^-/-^* macrophage states exhibited reduced expression of *Il10, Tgfb2*, leukotriene and prostaglandin synthesis gene (*Ch25h, Alox5, Alox15, Ptgs2*), and elevated levels of *Il1β*, *Il23a*, *Nos2* and *Trem1* (Fig. 3I). These data suggest that GPR65 promotes anti-inflammatory state transition and constrains inflammatory cytokine production.

Among differentially regulated cytokines in *Gpr65^-/-^* mice, combined IL-1β and IL-23 stimulation (*45*) induced IL-17A in peritoneal γδT cells *in vitro* (Fig. 3J), and neutralization of either IL-1β or IL-23 reduced IL-17A, while IL-6 was dispensable, for both endogenous IL-17A cytokines and *Il17a^IRES-GFP^* reporter (Fig. S14A-D). *In vivo*, IL-23 neutralization alone or in combination with IL-1β markedly improved *Gpr65^-/-^* mice survival (Fig. 3K), ameliorated hypothermia (Fig. 3L), and reduced serum IL-17A (Fig. 3M). These data demonstrated that myeloid-derived IL-1β and IL-23 drive GPR65-dependent activation of IL-17A. Intriguingly, IL-1β and IL-23 could elicit a stronger response in *Gpr65^-/-^* γδT cells, indicating that GPR65 likely regulates intrinsic responsiveness of γδT cells (Fig. 3N, Fig. S14E-G). Therefore, GPR65 acts in both myeloid cells and γδT cells to constrain systemic inflammatory pathology, connected by differentially induced IL-1β and IL-23 (Fig. 3O).

### GPR65 regulates anti-inflammatory and repair programs in macrophages

To understand how GPR65 modulates macrophage activation, we characterized genes that are induced synergistically by LPS and GPR65 activation (agonist BTB09089) (*46*) in BMDMs (Fig. 4A). This signature includes several anti-inflammatory and tissue-repair genes, such as *Il10, Areg, Nr4a1/2, Vegfa, Lif* and *Osm* (Fig. 4B). Notably, *Arg1*+ LPMs uniquely expressed a high level of *Gpr65* alongside GPR65-dependent genes (*Il10*, *Lif*, *Osm*, *Vegfa*), enriched for GPR65 signature (Fig. S13H) and were substantially reduced in *Gpr65^-/-^* mice, suggesting that Arg1+ LPMs represent a GPR65-dependent activation state *in vivo* (Fig. 4C).

**Figure 4.**
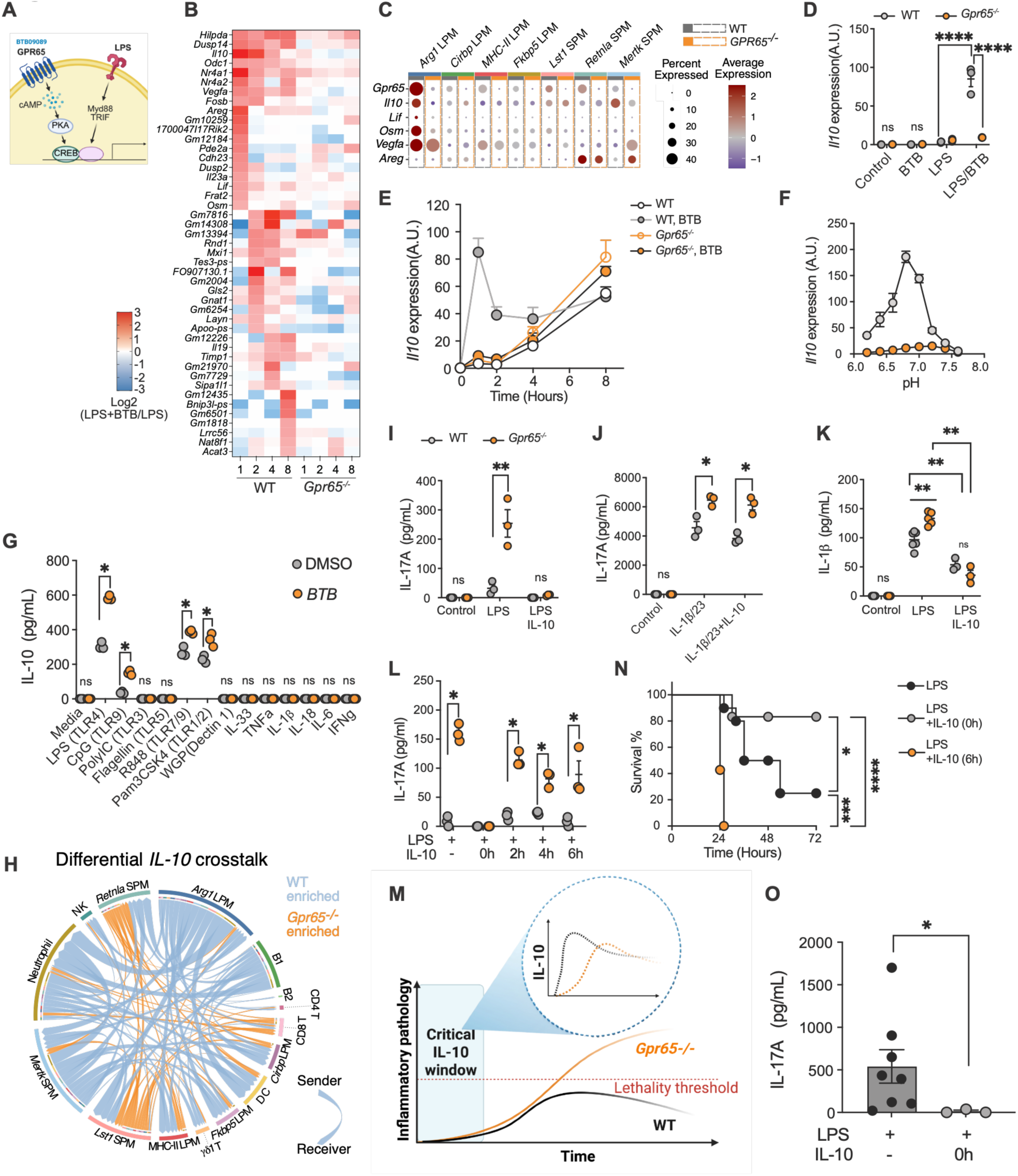
GPR65 couples extracellular acidification to anti-inflammatory and repair programs in macrophages. (A) A diagram of synergistic gene activation between GPR65 and TLR4. (B) Heatmap of differential gene activation (LPS+BTB vs LPS) in WT and *Gpr65^-/-^* BMDMs, at 1, 2, 4 and 8 hours (10 ng/mL LPS, BTB09089 30μM) (Data pooled from n=3-5 mice). (C) Dot plot of GPR65-dependent genes in peritoneal macrophage subsets 6 hours post-LPS challenge, based on ScRNA-seq analysis. (D) *Il10* mRNA expression in WT and *Gpr65^-/-^* BMDMs stimulated with LPS (10 ng/mL), BTB09089 (30 μM) for 1 hour or (E) various timepoints (n=3; each replicate is pooled from 3 mice). (F) *Il10* mRNA expression in BMDMs, stimulated with LPS (10 ng/mL) in different pH levels for 1 hour. (n=3; each replicate is pooled from 3 mice). (G) IL-10 cytokine in WT and *Gpr65^-/-^* peritoneal cells stimulated with different TLR ligands, cytokines, in combination with 30 μM BTB09089 for 3 hours. (n=3; each replicate is pooled from 3 mice). (H) ScRNA-Seq chord plot showing differential IL-10-associated cell-cell communication between immune cell populations 6 hours post-LPS challenge. (I) Supernatant IL-17A measured in WT and *Gpr65^-/-^* peritoneal cells treated with 1 μg/mL LPS and 20 ng/mL rIL-10 for 24 hours. (n=3; each replicate is pooled from 3 mice). (J) Supernatant IL-17A measured in WT and *Gpr65^-/-^* peritoneal cells treated with 20 ng/mL rIL-1β +rIL-23 with or without 20 ng/mL rIL-10 for 24 hours. (K) Supernatant IL-1β measured in WT and *Gpr65^-/-^* peritoneal cells treated with 1 μg/mL LPS +/- 20 ng/mL rIL-10 for 24 hours. (L) Supernatant IL-17A measured *in vitro* from WT and *Gpr65^-/-^* peritoneal cells 24 hours after stimulation with 1 μg/mL LPS, with 20 ng/mL rIL-10 added at various timepoints. (M) A diagram illustrating temporal impact of IL-10 on the inflammatory response. (N) Survival of *Gpr65^-/-^* mice injected with LPS (15 mg/Kg, i.p.), followed by PBS (n=10), 1 μg rIL-10 at 0 (n= 12) and 6 hours (n= 7). (O) Serum IL-17A in *Gpr65^-/-^* mice 6 hours post-LPS challenge. Data are presented as ± SEM. * p<0.05, ** p<0.01, *** p<0.005 **** p<0.0005

*Il10* is typically induced with a delayed kinetic in macrophages (*47*). It was rapidly induced at both the transcriptional and protein levels upon co-stimulation with LPS and BTB09089 (Fig. 4D-E, Fig. S15A), whereas inflammatory effectors, such as TNF, were unaffected (Fig. S15B). Extracellular acidification by either HCl or lactic acid, robustly induced *Il10* and *Areg* in WT but not in *Gpr65^-/-^* BMDMs, without affecting NF-κB activation (Fig. S15C). Moreover, *Il10* induction levels were pH-dependent, with peak sensitivity at pH (6.8-7.0) consistent with known pH range of GPR65 activation (Fig. 4F). This pH-dependent regulation of *Il10* was not limited to TLR4; GPR65 cooperates broadly with innate pattern recognition receptors (Fig. 4G), indicating that pH-sensing is a general mechanism to regulate inflammatory responses in innate defense.

To determine how GPR65 restrains IL-17A production, we investigated whether defective IL-10 signaling in macrophages contributed to the heightened γδT17 response. We found that *Gpr65^-/-^* peritoneal macrophages secreted less IL-10 than WT cells in response to LPS (Fig.S16A-B). Moreover, cell-cell communication analysis of scRNA-seq revealed that IL-10 crosstalk was dominant in WT, marked by *Arg1*+ macrophages to *Lst1^+^* SPM, MHC-II^hi^ LPM and neutrophils (Fig. 4H). IL-10 can act either on macrophages as an autocrine (*48*, *49*) or on lymphocytes as a paracrine (*50*, *51*). We found that IL-10 suppressed γδT-derived IL-17A from *Gpr65^-/-^* peritoneal exudates in response to LPS (Fig. 4I, Fig. S16C), but not to cytokine stimulation *in vitro* (Fig. 4J), suggesting that IL-10 does not directly repress γδT cell activation. Consistent with this, conditioned media from peritoneal cells treated with LPS and IL-10 simultaneously failed to activate IL-17A, but conditioned media from LPS alone or spiked-in with IL-10 after LPS activation, did not suppress IL-17A (Fig. S16D-E). These data indicate that IL-10 regulates IL-17A production by tuning macrophage-derived activating cytokines. Indeed, we found higher IL-1β secretion in *Gpr65^-/-^* cells after LPS *in vitro,* which was inhibited by exogenous IL-10 (Fig. 4K). These findings suggest that GPR65 promotes an anti-inflammatory regulatory macrophage network, in which IL-10 controls IL-17A production by restraining pro-inflammatory cytokine production.

Although IL-10 is widely recognized as an anti-inflammatory cytokine, its expression frequently correlates with disease severity (*52*, *53*), suggesting that the magnitude of IL-10 production is not sufficient to determine its protective function. It’s been proposed that the anti-inflammatory effects of IL-10 are dependent on the timing of inflammatory exposure (*47*, *54*). The observation that GPR65 significantly advanced the activation kinetics of *Il10* motivated us to test whether the early induction of IL-10 is critical for containing systemic inflammatory response. Using the *in vitro* peritoneal IL-17A production assay, we administered exogenous IL-10 from 0 to 6 hours post LPS and observed a critical window for the suppressive effect: IL-10 administration within two hours of LPS challenge potently suppressed IL-17 responses, whereas delayed addition markedly reduced the efficacy (Fig. 4L-M). Correspondingly, *in vivo* administration of recombinant IL-10 at the time of LPS challenge reduced systemic IL-17A and protected *Gpr65^-/-^* mice from sepsis mortality, whereas delayed treatment failed to improve survival (Fig. 4N-O). These data suggest that the protective effects of IL-10 are dictated by when, not just how much IL-10 is produced. Together these findings establish GPR65 as a key environmental sensor that integrates tissue environment with innate immune signaling to regulate the kinetics and amplitude of IL-10 production, thereby constraining inflammatory macrophage activation.

### GPR65 regulates the intrinsic responsiveness of γδT cells

To validate the intrinsic role of GPR65 on γδT *in vivo*, we injected *Il17a^IRES-GFP^* and *Il17a^IRES-GFP^ Gpr65^-/-^* mice with IL-17A activating cytokines IL-1*β* and IL-23 (i.p.). We observed a marked increase in IL-17A+ γδT cells in *Gpr65^-/-^* background, across the peritoneum, liver and lungs (Fig. 5A). Unlike *αβ*T cells, γδT cell subsets are developmentally imprinted in the thymus, with cytokine output strongly coupled to Vγ/Vδ usage (*55–59*) However, GPR65 deficiency did not affect the total abundance of γδT cells (Fig. 5B, Fig. S17A) or the composition of TCRγδ sub-types (Fig. 5C, Fig. S17B-C). Consistent with this, scRNA-seq analysis revealed that *Gpr65* deficiency did not alter the relative abundance of γδT cytokine subsets in the peritoneum, including the γδT17 (*Rorc*, *Sox13*, *Maf*, *Il23r*), γδT1 (*Ifng*, *Tbx21*, *Klrd1*) and a quiescent population (*Tcf7*, *Lef1*, *Cd28*) (Fig. 5 D-E, Fig. S18 A-B). Instead, we observed an upward shift in expression of γδT17-associated genes (Fig. S18C). This was more significant in bulk RNA-seq analysis of sorted peritoneal γδT cells at baseline: an elevated expression of γδT17/Th17 programs (*Il1r1, Il23r, Il12rb1, Rorc, Sox13, Maf)* and reduced expression of IFN-γ-producing programs (*Stat4, Cd27, Eomes*) (Fig. 5F), indicating transcriptional reprogramming toward γδT17 lineage (*60*). We confirmed increased proportions of IL-1R1-expressing *Gpr65^-/-^* γδT cells (Fig. 5G-H). In response to cytokines, *Gpr65^-/-^*γδT cells exhibited heightened responsiveness, producing more IL-17A than WT when the concentrations of either IL-1β or IL-23 was reduced *vitro* (Fig. 5I, Fig. S17D), indicating that *Gpr65^-/-^* γδT cells are poised for activation at a lowered cytokine response threshold.

**Figure 5.**
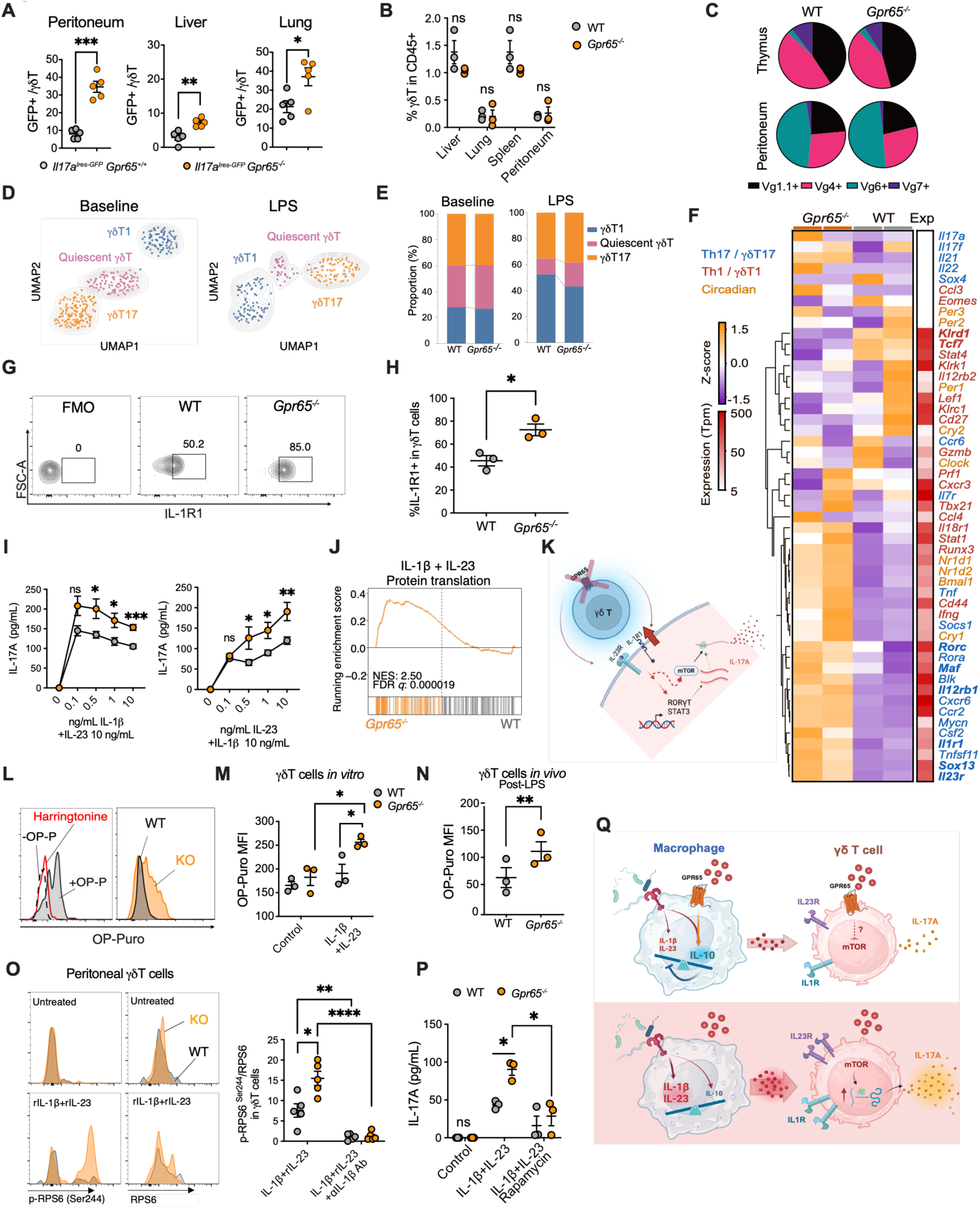
GPR65 regulates the responsiveness of γδT cells to cytokines. (A) GFP+ in γδT cells of various tissues 24 hours post-treatment with rIL-1β and rIL-23 (1 μg/mouse, i.p.), in *Il17a^ires-gfp^ Gpr65^+/+^* or *Il17a^ires-gfp^ Gpr65^-/-^* mice (n=5). (B) Baseline proportions of γδT cells in CD45^+^ cells in various tissues (n=3). (C) Pie charts depicting percentages of Vγ subsets in peritoneum and thymus of WT and *Gpr65^-/-^* mice (n=3). (D) ScRNA-seq UMAP analysis of 202 re-clustered peritoneal γδT cells at baseline and 6 hours post-LPS treatment of WT and *Gpr65^-/-^* mice. (E) Bar graphs of γδT subsets before and 6 hours after LPS challenge, from ScRNA-seq analysis. (F) Heat map of DEGs in sorted peritoneal γδT cells in WT and *Gpr65^-/-^* mice at baseline. Each replicate is a pool of 2 mice. (G) Flow cytometry analysis and (H) quantification of IL-1R1 in peritoneal γδT cells (n=3) at homeostasis. (I) Supernatant IL-17A measured at 24 hours in peritoneal cells treated with rIL-1β and rIL-23 at different doses. Statistical significance was determined by multiple unpaired two-tailed t-tests with adjustment for multiple comparisons using the Holm-Šídák method. (J) Gene set enrichment analysis of expanded peritoneal γδT cells (day 8) from WT and *Gpr65^-/-^* mice after treatment with 10 ng/mL of rIL-1β and rIL-23 for 24 hours. (K) A diagram of the role of GPR65 in restraining mTOR-IL-17A axis in γδT cells. (L) Flow cytometry analysis of OP-Puro uptake in peritoneal γδT cells. (M) OP-Puro uptake in WT and *Gpr65^-/-^* peritoneal γδT cells treated with rIL-1β and rIL-23 (10 ng/mL) for 24 hours. (N) OP-Puro uptake in peritoneal γδT cells of WT and *Gpr65^-/-^* mice injected with LPS (15 mg/Kg i.p.) for 5 hours. (O) Flow cytometry analysis of p-RPS6^Ser244^ and total RPS6 expression in untreated and cytokine-treated peritoneal γδT cells. Quantification of p-RPS6^Ser244^ to total RPS6 MFI ratio among RPS6+ cells in response to rIL-1β and rIL-23 (10 ng/mL) +/- (2 μg/mL) αIL-1β neutralizing antibody for 24 hours. (P) Supernatant IL-17A in WT and *Gpr65^-/-^* peritoneal cells treated for 24 hours with rIL-1β and rIL-23 (10 ng/mL), rapamycin 50nM. (n=3) (Q) A diagram of the role of GPR65 in macrophage-γδT cell circuitry. Data are presented as ± SEM. * p<0.05, ** p<0.01, *** p<0.005

To further investigate the basis for enhanced IL-17A production, we performed differential expression analysis of γδT cells stimulated with IL-1β/IL-23. Translation-related pathways were among the most significantly enriched programs in *Gpr65^-/-^* γδT cells (Fig. 5J, Fig S18D-E). Because activation of γδT17 and Th17 cells is coupled to increased glycolysis (*61*, *62*), which supplies metabolic resources for protein synthesis, we hypothesized that enhanced cytokine responsiveness in *Gpr65^-/-^* γδT cells augments mTOR-dependent translation, thereby increasing IL-17A protein production (Fig. 5K). Consistent with this model, OP-puromycin metabolic labeling revealed significantly higher translational activity in *Gpr65^-/-^* γδT following IL-1β/IL-23 stimulation *in vitro* (Fig. 5L-M). Similarly, LPS challenge *in vivo* induced greater OP-Puro incorporation in *Gpr65^-/-^* γδT cells, but not in αβ T cells (Fig. 5N; Fig. S19), demonstrating selective metabolic rewiring by GPR65 in γδT cells. *Gpr65^-/-^* γδT cells also exhibited increased phosphorylation of ribosomal protein S6 (p-RPS6) (*63*), a downstream readout of mTORC1-mediated activation of S6 kinase, consistent with enhanced translational activity (Fig. 5O). Importantly, inhibition of mTOR with rapamycin abolished the increased IL-17A production in *Gpr65^-/-^* γδT cells (Fig. 5P). Together, these findings demonstrate that GPR65 restrains γδT17 effector function by limiting cytokine-driven metabolic reprogramming and mTOR-dependent translation, thereby preventing excessive IL-17A production (Fig. 5Q).

Our findings support that pH sensing via GPR65 coordinates antimicrobial defense with protection from inflammatory pathology. GPR65 deficiency increased mortality during systemic *Listeria* infection despite comparable bacterial burden. In endotoxemia, our results establish a dual-layer regulatory circuit through which GPR65 coordinates inflammatory tolerance. In macrophages, GPR65 accelerates IL10-mediated negative feedback to limit IL-1β and IL-23 production. In γδT cells, GPR65 raises the activation threshold and suppresses mTOR-dependent translation. These complementary mechanisms constitute an “AND” gate innate circuitry that couples extracellular pH sensing to coordinated regulation of inflammatory cytokine production and responsiveness. Together, the results support a model in which physiological changes accompanying inflammation provide regulatory information that guides immune cells to contain inflammatory pathology while remaining compatible with antimicrobial resistance.

## Discussion

Negative-feedback regulation generates complex behaviors in biological systems, including stability, adaptation, sensitivity to relative changes, and oscillatory dynamics. In control theory, negative feedback creates a “closed-loop” when the system’s output is monitored and fed back to adjust the response, whereas an “open-loop” system responds to an input without evaluating the resulting outcome. At the level of cells, many immune responses operate as closed-loop systems as a result of transcriptionally encoded negative regulators. However, at the level of tissues, canonical inflammatory activating and regulatory mechanisms operate within an open loop - recognition of a threat initiates both inflammatory effectors and predetermined programs of negative regulation, but these programs do not directly assess the physiological consequences of the response. A closed-loop inflammatory control requires the immune system to monitor the evolving conditions of the tissue or the host during inflammation. Extracellular pH is well suited to this function because it is well-maintained at homeostasis, quantitatively measured by mammalian cells, and reflects an integrative signal of cellular and tissue states that accompany inflammatory stress (*2*). By sensing acidification, GPR65 couples these states within the tissue environment to coordinated regulation of macrophage and γδT cell responses. This feedback architecture enables inflammation to be adjusted not only according to the initiating threat, but also according to its physiological cost to the host (*16*). Another emerging mode of inflammatory regulation beyond the immune system is neuronal control (*64*, *65*). Rather than creating distinct suppressive pathways, tissue-derived, neuronal, and endocrine signals may converge on an existing regulatory arm of the open-loop circuit, such as IL-10, and tune their magnitude or kinetics. Such regulatory inputs may establish a “closed-loop” inflammatory control that collectively match the magnitude of inflammation to the requirements of host defense while limiting its pathological effects on tissues.

IL-10 is a well-known anti-inflammatory cytokine, yet its induction during severe inflammation does not necessarily confer effective protection. This apparent discrepancy highlights a distinction between the abundance of an anti-inflammatory mediator and its ability to act. Our findings demonstrate a marked dependence of IL-10 on the timing of its availability: early administration restrains inflammatory amplification and improves survival, whereas delayed administration is ineffective. This suggests that the outcome of the inflammatory response is governed by kinetic control, in which the timing of signaling can be as biologically important as its magnitude. GPR65-dependent regulation provides an environmental input into this temporal control by accelerating IL-10 induction, thereby enabling an endogenous suppressive program to contain inflammatory injury and contribute to disease tolerance. More broadly, other GPCR ligands that also signal through Gαs, such as prostaglandin E2 (*66*, *67*), adenosine (*68*), CGRP (*69*), can enhance IL-10 production in activated macrophages. Complementing this diversity of physiological inputs, we observed that GPR65 activation enhanced IL-10 induction downstream of most of the pattern-recognition receptors. Together, these observations support a model in which environmental and microbial signals converge on IL-10 regulation, allowing immune cells to adjust their responses to both inflammatory stimulation and the evolving physiological state of the tissue.

Immune circuits distribute the control of effector cytokines across interacting cell populations, creating multiple regulatory checkpoints for inflammatory output. In our study, GPR65 constrains both the production of γδT cell-activating cytokines and the responsiveness of γδT cells. By acting at both the input and response arms of this macrophage-γδT circuit, GPR65 establishes a “dual-gated” environment-dependent checkpoint to prevent inappropriate IL-17A production. This architecture may be particularly advantageous for regulation by environmental signals. Because immune cells are distributed across tissues and can migrate between compartments, sensing a shared cue allows distinct cell types to coordinate their responses according to the local environment. Regulation at two points also increases robustness: fluctuations in either cytokine production or lymphocyte responsiveness alone are less likely to elicit an excessive effector response. Such control may be important for high-gain inflammatory programs such as the IL-17A response, which promotes neutrophil recruitment and activation and can rapidly amplify tissue inflammation (*39*, *40*). Thus, partitioned pH sensing within an immune circuitry may permit potent host-protective responses while imposing multiple safeguards against inflammatory pathology.

A notable feature of pH sensing is its distributed sensitivity: rather than relying on a single sensor operating around one set point (e.g. blood glucose), mammalian cells employ multiple proton-sensitive mechanisms with distinct but overlapping response ranges, enabling detection across 4-5 log concentration scales (*16*). Among proton-sensing GPCRs, GPR4, in vascular endothelial and renal collecting duct cells can respond near physiological pH; GPR65, prominently in immune cells, responds to mild extracellular acidification; and GPR68, more ubiquitously expressed, exhibits activation at lower pH. This variation could enable extracellular acidification of differing magnitude to engage different combinations of cell types and regulatory responses. As acidification progresses, neuronal ASICs and TRPV1 become activated and provide a route to connect severe local tissue stress with nociception and organismal behavior. In addition, when intracellular pH also declines, proton-sensitive transcriptional condensates provide another layer of control that modifies global inflammatory gene expression (*45*). Thus, changes in the magnitude and compartmental distribution of acidity may engage complementary mechanisms that connect immune regulation, cellular adaptation, and sensory responses. This distributed sensing architecture enables pH to convey information about tissue stress across biological scales. Whether and how these mechanisms cooperate to restore acid–base homeostasis, limit inflammatory injury, or both remains an important question.

## Materials and Methods

### Animals

The following mouse strains were purchased from The Jackson Laboratory: C57BL/6J (000664), IL17A-IRES-GFP-KI (C57BL/6-*Il17a^tm1Bcgen/J^*, 018472), *CD4-Cre (*B6.Cg-Tg*(Cd4-cre)^1Cwi/BfluJ^,* 022071), *Lyz2-Cre (*B6.129P2-*Lyz2^tm1(cre)Ifo/J^,* 004781), ACTBFLPe mice (B6.Cg-Tg(ACTFLPe)*^9205Dym/J^,* Jax 005703). *Gpr65^-/-^* (*Gpr65^tm1a(KOMP)Wtsi^*) and *Gpr68^-/-^* (*Gpr68^em1(IMPC)Bay^*) were purchased from KOMP repository and were crossed with C57BL/6J for at least 5 generations.

The *Gpr65^tm1a(KOMP)Wtsi^* strain contains a “Knockout First, Reporter-tagged insertion” with conditional potential and was used as the germline null allele, referred to throughout as *Gpr65^-/-^*. To generate Gpr65 conditional allele, the *Gpr65^tm1a(KOMP)Wtsi^* strain was first crossed to ACTB-FLPe mice to excise the reporter cassette, yielding the floxed allele (*Gpr65*^fl^); FLPe-negative progeny were selected by backcrossing to C57BL/6J. Lineage-restricted deletion was achieved by crossing *Gpr65^fl/fl^* to *Lyz2-Cre*, *CD4-Cre* and *Tcrd-creERT2*.

All animal experiments were approved by Yale University or Boston Children’s Hospital Animal Care and Use Committee. All experimental data were collected from male mice between 8 and 12 weeks of age. All mice were maintained in a specific pathogen-free facility, and animal experimentation was conducted in accordance with institutional guidelines.

### Cell lines

All cell lines were cultured at 37°C with 5% CO_2_. L929 cells were cultured in RPMI media supplemented with 10% FBS, 1x GlutaMAX, 100 U/mL Penicillin-Streptomycin, 1 mM Sodium Pyruvate, and 10 mM HEPES (complete RPMI).

### Primary cell culture

Bone marrow-derived macrophages (BMDMs) were differentiated from bone marrow cells and cultured in macrophage growth medium (MGM) (RPMI, 2 mM L-glutamine, 1 mM sodium pyruvate, 10 mM HEPES, 200 U/mL penicillin/streptomycin, 10% FBS, 50 µM 2-mercaptoethanol and 20% L929-conditioned media). The freshly isolated bone marrow cells from murine femurs and tibias were re-suspended in MGM and plated on TC-treated plates overnight. The non-adherent cells were harvested the following day (Day 1) and re-plated in 15 cm non-tissue culture (TC) treated Petri dishes per ∼10 million bone marrow cells at 37°C in a 5% CO_2_ incubator. Cells were re-fed on day 4 with another 15 ml fresh MGM. Cells were collected with 3 mM ice-cold PBS-EDTA on day 6-7.

For gene expression analysis, differentiated BMDMs were seeded into 12-well TC-treated plates at a density of 750,000 cells/well in MGM the day before the experiment.

For cytokine analysis, differentiated BMDMs were seeded into 96-well tissue culture plates at a density of 100,000 cells/well in MGM adjusted to pH 7.4. Cells were allowed to rest at room temperature (RT) within TC hood for one hour to allow even distribution within the well, followed by overnight incubation at 37°C. Next day, BMDMs were treated with LPS 10ng/mL, BTB 30μM, or both LPS+BTB at various specified timepoints. BMDMs were also treated with LPS 10 ng/mL in media of different pH conditions.

For peritoneal cells, freshly harvested cells were plated at 100,000 cells/well in complete RPMI and immediately treated with LPS, recombinant cytokines, inhibitors or vehicle controls as indicated in figure legends.

### Preparation of pH medium

pH medium was prepared using special RPMI-1640 without sodium bicarbonate (Sigma R7388) and supplement with sodium bicarbonate to the concentration based on chemical equilibrium. The media pH was further adjusted to desired pH value using HCl (1 M) or NaOH (1 M). The cells were incubated at the indicated pH for at least 4 hours if without specification.

### Peritoneal lavage

Peritoneal lavage was performed by intraperitoneal injection of ice cold 5 mL sterile 1xPBS containing 3mM EDTA. Following gentle massage of the peritoneal cavity for 30 seconds, lavage fluid was recovered using a sterile syringe, centrifuged at 500xG for 3 mins and re-suspended in complete RPMI medium.

### Listeria monocytogenes infection in vivo

For *Listeria monocytogenes* (strain 10403s, originally from Dr. Daniel Portnoy at University of California, Berkley) and isogenic listeriolysin O-deficient mutant (ΔLLO), a single colony was inoculated into brain-heart infusion (BHI) broth and grown at 37 °C with shaking. Bacteria were washed once in PBS and resuspended in fresh BHI. Immediately before injection, the suspension was diluted in sterile PBS, and each mouse was injected retro-orbitally with 4×10^4^ colony-forming units (CFU) of WT or ΔLLO *Listeria monocytogenes*.

Livers and spleens were harvested and weighted before the onset of moribundity. Tissue homogenates were prepared by pushing each organ through a 70 µm cell strainer with a syringe plunger into sterile PBS. Serial dilutions of homogenate were prepared in 1% Triton X-100 and plated on BHI agar and incubated overnight at 37 °C for colony quantification.

### Flu infection *in vivo*

Influenza A virus (A/WSN/33, originally from Dr. Akiko Iwasaki at Yale) was propagated in Madin-Darby canine kidney (MDCK) cells and stored in single-use aliquots at −80 °C. Viral titers were determined by plaque assay using MDCK monolayers following a single freeze-thaw cycle. Mice were anesthetized via intraperitoneal administration of ketamine and xylazine, then inoculated intranasally with 400-600 plaque-forming units (PFU) suspended in 30 µL of sterile 1x PBS. Control mice received an equal volume of vehicle alone.

### Legionella pneumophila infection in vivo

*Legionella pneumophila* serogroup 1 strain JR32 (wild type, originally from Dr. Craig R. Roy at Yale) was recovered from frozen stocks onto charcoal-yeast extract agar and grown for 2 days at 37 °C. Single colonies were then inoculated into ACES-buffered yeast extract (AYE) broth and cultured overnight at 37 °C with shaking to an optical density (OD) around 1 at 600 nm, corresponding to post-exponential phase. Cultures were diluted in sterile PBS, and mice anesthetized with ketamine and xylazine received 2.5 × 10^7^ CFU in 40 µL PBS intranasally.

### *Listeria* infection in BMDMs *in vitro*

Primary BMDMs were seeded at 250,000 cells in 500 μL of antibiotic-free complete RPMI per well of a 24-well TC-treated plate. Cells were infected with WT or ΔLLO *Listeria monocytogenes* strain 10403s at a multiplicity of infection (MOI) of 1. Bacteria were cultured in BHI broth at 30°C to mid-log phase (OD₆₀₀ = 0.4-0.6) and added to BMDMs in antibiotic-free DMEM (Gibco™, 10566016) supplemented with 10% fetal bovine serum. After 1 hour of infection, cells were incubated in a medium containing gentamicin (30-50 μg/mL) (Gibco™ 15750060) to eliminate extracellular bacteria. At the indicated time point, macrophages were washed with PBS and lysed in 1% saponin for 10 minutes at 4°C. Lysates were serially diluted in PBS and plated on BHI agar plates. Plates were incubated overnight at 37°C, and colony-forming units (CFUs) were enumerated to quantify viable intracellular bacteria.

### LPS sepsis model

For endotoxemia experiments, mice were administered Lipopolysaccharide purified from Escherichia coli serotype O55:B5 (Sigma #L2880) (LPS; 10-15 mg/kg, intraperitoneally). To minimize batch-to-batch variations, a bulk order of LPS was reconstituted with PBS with continuous mixing, and aliquoted at 10 mg/mL for working stock stored at −80 °C. The LD50 dose of WT male mice (8-12 weeks) for each aliquoted batch was determined after 1 frozen-thawing cycle. Humane endpoint criteria included reduced body temperature below 25°C or inability to right itself.

### Blood gas and physiological analysis

∼100 uL of whole blood was collected by retro-orbital bleeds and immediately analyzed using the i-STAT1 handheld analyzer (Abbott) with CG4+ cartridges according to the manufacturer’s instructions.

Blood oxygen saturation, respiratory rate, and heart rate were measured by pulse oximetry using the MouseOx Plus system (Starr Life Sciences). Core body temperature was measured by rectal probe thermometry using a TH-5 Thermalert monitor (Physitemp Instruments).

### RNA isolation and qRT-PCR

For mouse tissues, a segment of tissue was immediately transferred into 1 mL ice-cold TRIzol after harvest. Harvested tissues were homogenized in 1 mL ice-cold TRIzol Reagent (Thermo Fisher Scientific) using a bead homogenizer until complete dissociation is achieved. Homogenates were centrifuged to exclude tissue debris. Chloroform (200μL) was added to each sample followed by vigorous mixing for 1 minute and centrifugation at 14,000 rpm for 15 mins at 4°C. The aqueous phase was carefully transferred to a fresh tube, avoiding disruption of the interphase, and mixed with an equal volume of 70% ethanol. RNA was purified using Qiagen RNeasy kit (74106) according to the manufacturer’s instructions. RNA was eluted in 30-50 μL RNAse-free water. To maximize yield, eluates were reapplied to the column for a second elution step. cDNA was reverse-transcribed with MMLV reverse transcriptase using oligo-dT20 primers. qRT-PCR was performed on a CFX384 Real-Time System (Bio-Rad) using PerfeCTa SYBR Green SuperMix. Relative expression units were calculated as transcript levels of target genes over 1/1000 of *Rpl13a*. Primers used for qRT-PCR are listed in Table S2.

For cell cultures, cells were first washed with ice cold PBS and collected with RNeasy kit (Qiagen) or VAMNE Magnetic Cell/Tissue Total RNA Kit.

### ELISA

The following cytokines were measured in supernatants by ELISA according to the manufacturer’s instructions or customized protocol: IL-6 (R&D, DY406-05), TNFa (R&D, DY410-05), IFNγ (R&D, DY485), IL-1β (Biolegend, #432604), IL-17A (R&D, DY421-05; Biolegend, #432501), IL-23 (Biolegend, #433704), IL-10 (R&D, DY41705; Biolegend, #431411).

Briefly, 96-well ELISA plates were coated with 50 μL/well anti-mouse capture antibody diluted according to the manufacturer’s instructions and incubated overnight at 4°C. Plates were then blocked with assay diluent or 1% BSA in PBS for 1 hour at RT. Standards and samples were added to the wells (50μL/well) and incubated for 2 hours at RT, followed by washing. The detection antibody, diluted according to the manufacturer’s instructions, was added (50 μL/well) and incubated for 1-2 hours at RT. Following additional washing, horseradish peroxidase (HRP) was added and incubated for 30 min at RT. Plates were washed thoroughly before addition of tetramethylbenzidine (TMB) substrate (50 μL), which was allowed to develop for up to 30 min. The reaction was stopped with 2 N H₂SO₄ (25 μL/well), and absorbance was measured at 450 nm, with background correction at 560 nm using a Tecan microplate reader. Serum dilution was optimized for each cytokine: TNF (R&D 1:10), IL-6 (R&D 1:50), IFNγ (R&D 1:5), IL-17A (R&D 1:5; Biolegend undiluted), IL-23 (Biolegend undiluted), IL-1β (Biolegend, undiluted).

### Generation of Bone Marrow Chimeras

WT recipient mice were lethally irradiated by receiving split-dose irradiation (5 Gy each, spaced by 3 hours) and were reconstituted with bone marrow (1-2 x10^7^) isolated from WT or *Gpr65^-/-^* donor mice via tail vein injection. Chimeras received sulfatrim water and were served with a soft diet for two weeks after bone marrow transfer. Experiments were performed 8 weeks after bone marrow reconstitution.

### *In vivo* cytokine and antibody administration

WT, *Gpr65^-/-^, Il17a^Ires-GFP^ Gpr65^+/+^* or *Il17a ^Ires-GFP^ Gpr65^-/-^* mice were administered recombinant IL-1β and IL-23 (1 μg/mouse; i.p), recombinant IFNγ (1 μg/mouse/dose; i.v.), recombinant IL-17A (1 μg/mouse/dose; i.v.), recombinant IL-10 (1 μg/mouse; i.p), α-IL-17A blocking antibody (200 μg/dose/mouse, i.v), α-IL-23A/α-IL-1β (200μg/ mouse, i.p), α-IL-23A (200μg/ mouse, i.p), α-TCRγδ antibody (500 μg/mouse/dose; R.O). At 24 hours post injection, tissues were harvested and processed into single-cell suspensions for flow cytometric analysis of GFP expression. *I.V.: Intravenous; I.P: Intraperitoneal; R.O: retro-orbital

### Tissue processing and flow cytometry

Spleen, mesenteric lymph nodes, thymus, lung and liver were cleaned from excess fat and minced with the end of a syringe plunger. The homogenates were filtered with ice cold 1x PBS through a 70μm cell strainer into a 50 mL Falcon tube. Lungs and livers were further digested with a warm solution of collagenase IV (Worthington, LS004189) at 2 μg/mL in 1x PBS for 30 mins at 37°C. Cells were centrifuged at 500xG for 3 mins followed by re-suspension in 1x PBS. Peritoneal cells were collected by lavage with 5 mL 1x PBS-EDTA.

Single cell suspensions were pre-incubated with anti-CD16/32 (1:400) before staining with surface fluorescent conjugated antibodies (table S1; 1:400) in 100μL staining buffer (1xPBS containing 1%BSA; PBS-BSA) for 30 minutes on ice.

For staining IL-1 receptor, cells were incubated with surface antibodies at 4°C for 30 minutes, washed with PBS-BSA at 500xG for 3 mins followed by incubation with anti-IL-1R1 antibody for 2 hours at 37°C.

For intracellular staining of IL-17A, cells were first stained with surface fluorescent conjugated antibodies (Table S1; 1:400) for 30 minutes on ice. After washing, cells were fixed using the fixation/permeabilization concentrate (1:4 with diluent) (Foxp3/Transcription Factor Staining Buffer Set; BD, Biosciences) for 1 hour at RT. Next, cells were permeabilized with 200μL of Permeabilization Buffer (1:10 with de-ionized water) (Foxp3/Transcription Factor Staining Buffer Set; BD, Biosciences), centrifuged at 500xG for 3 minutes, followed by incubation with the intracellular antibody (Table S1, 1:200 in 1x Permeabilization buffer) for at least 30 minutes at RT. Flow cytometry data were acquired on LSRII Analyzers (BD Biosciences) and then analyzed with FlowJo program.

### Sorting of peritoneal γδT cell

After performing peritoneal lavage, cells were centrifuged at 500xG for 3 mins in PBS and pre-incubated with anti-CD16/32 (1:200) to block Fc receptors. Next, cells were stained with a cocktail of fluorophore-conjugated surface antibodies (1:200): anti-CD11b-Pacific Blue, anti-CD3-FITC, anti-TCRβ-PE-Cy7 and anti-TCRγδ-PE at 4°C for 30 minutes. Cells were washed twice with PBS and re-suspended in 500 mL of complete RPMI kept on ice. γδT cells were sorted using BD FACS Melody by gating on CD11b-, CD3+, TCRβ-, TCRγδ+ population.

### Peritoneal γδT cell expansion

Sorted γδT cells were seeded in tissue-culture 96 well plates that were pre-coated with anti-TCRγδ (1μg/mL) for 2 hours at 37°C. Cultures were maintained in complete RPMI medium supplemented with recombinant murine IL-2 (10 ng/mL), IL-7 (20 ng/mL), IL-15 (10 ng/mL), IL-23 (10 ng/mL), and IL-1β (10 ng/mL) for 3 days. Cells were then transferred to fresh cytokine-containing medium supplemented with IL-2, IL-7, and IL-15, but without IL-23 or IL-1β. Expanded γδT cells were harvested on days 8-10 for downstream analyses.

### Cytokine profiling array

Peritoneal supernatants are obtained by lavage with 2mL of ice cold 1x PBS-EDTA. Lavages from multiple mice were pooled. Cytokines were analyzed using a mouse cytokine profiler array according to the manufacturer’s instructions (R&D, #ARY006). Briefly, array membranes pre-spotted with capture antibodies were incubated with samples overnight at 4°C, followed by incubation with a cocktail of biotinylated detection antibodies and streptavidin-horseradish peroxidase. Signals were detected by chemiluminescence. Array membranes from matched WT and *Gpr65^-/-^* samples were imaged simultaneously to ensure comparable exposure. Spot intensities were quantified by densitometry using ImageJ software. Background signals were subtracted for each spot before normalization to the positive control spots.

### RNA-seq sample preparation and analysis

For bulk RNA-seq of BMDMs, sequencing libraries were prepared using either the Illumina TruSeq Stranded mRNA or NEBNext Ultra II Stranded mRNA protocol and sequenced on an Illumina NextSeq 500 using paired-end 38- or 76-bp reads. Reads were pseudo-aligned to the mouse GRCm38 transcriptome (Ensembl release 90) using Kallisto with default settings. Transcript IDs were mapped to official gene symbols using BioMart in R. Expression was quantified as TPM or normalized counts, with transcript-level values summed to obtain gene-level expression.

For bulk RNA-seq of sorted γδT cells, 3000-7000 cells were lysed in 200μL of Trizol. Sequencing library construction and sequencing were performed commercially by GENEWIZ using an ultra-low-input RNA sequencing workflow, with library preparation and sequencing performed to a depth of approximately 20 million reads per sample.

### Single cell RNA sequencing and preprocessing

The scRNA-seq analysis was performed on peritoneal cells isolated from mice 6 hours post-injection with LPS (12.5 mg/Kg i.p) or PBS. Cells were re-suspended in 500 μL of ACK red blood cell lysis buffer for 2-3 minutes and washed twice with PBS-BSA. Over 90% viability was confirmed using a hemocytometer and Trypan Blue. Cell counts were determined using the Denovix Cell Drop automatic cell counter. Approximately 1-2 million cells per sample were used for antibody-based cell hashing. Following hashing, cells were manually counted using hemocytometer at 1:10 dilution with trypan blue exclusion and re-suspended in PBS-BSA. Cells from individual mice were pooled by experimental group, generating four pools: WT untreated control, WT LPS-treated, *Gpr65^-/-^* untreated control, *Gpr65^-/-^* LPS-treated. For each pool, 50,000 cells were loaded and transcriptomes were captured using the 10X NextGEM 3’ v3.1 scRNA-seq kit. Library quality was evaluated using an Agilent Tapestation and sequencing was performed on a NovaSeq 6000 with assistance from the Broad Walkup sequencing core.

FASTQs were processed using Cell Ranger (v9.0.1) on Enkefalos (E3) HPCs from Boston Children’s Hospital provided by Research Informatics, including alignment to the mouse reference genome (mm10 v2020-A) and generation of gene-expression and feature-barcode count matrices. Subsequent analyses were performed using Seurat (v5.5.0) in R (v4.4.3). The four genotype-treatment datasets were initially processed independently. Cells containing at least 500 UMIs, 200 detected genes, and no more than 20% mitochondrial RNA were retained prior to hashtag demultiplexing. Antibody-derived hashtag oligonucleotide (HTO) counts were normalized using centered log-ratio transformation and demultiplexed using HTODemux (positive.quantile = 0.99). Only HTO singlets were retained and assigned to their respective biological replicates.

RNA counts were log-normalized (scale factor = 10,000), and up to 5,000 highly variable genes were selected for principal-component analysis (PCA; 48 components). The first 20 principal components were used for nearest-neighbor graph construction (k.param = 10), Leiden clustering (algorithm = 4, resolution = 3.5), and UMAP embedding (min.dist = 0.3). A second quality-control filter retained cells expressing 1,000-6,000 genes with less than 10% mitochondrial RNA, followed by reprocessing using the same parameters. All cells were run on the same sequencing batch and subsequently processed without integration or batch correction to preserve potential genotype- and treatment-dependent transcriptional differences. A random seed of 1 was used for reproducibility.

Cell populations were manually annotated using established lineage-specific markers and transcriptional profiles, including LPMs (*Gata6*), SPMs (*Sdc1*), B cells (*Cd19*), T cells (*Cd3e*), NK cells (*Ncr1*), DCs (*Zbtb46*), neutrophils (*S100a8*), and ILC2 (*Il1rl1*). Selected populations were iteratively re-clustered at higher resolutions (6.5-10.5) to resolve finer cellular heterogeneity and filter out populations unfit for analysis (*70*). LPMs were further classified into *Arg^+^*, *Cirbp+*, MHC-II^hi^, and *Fkbp5^hi^* populations, and SPMs into *Mertk ^hi^*, *Retnla^+^*, and *Lst1^+^* populations. Cells with detectable *Trdc* expression within selected T and NK cell populations were reassigned as γδT cells. Clusters exhibiting stress-associated, mixed-lineage, or cell-cycle-associated transcriptional profiles were annotated as stressed cells, putative doublets, or cycling cells, respectively and filtered out for downstream analysis.

### Differential gene expression analysis

Raw RNA UMI counts were summed across cells within each biological replicate, generating 12 pseudobulk profiles (three mice per genotype-treatment group). Differential expression was assessed using DESeq2 (v1.46.0) (*71*), with separate models fitted for WT and *Gpr65^-/-^* mice to compare LPS-treated and baseline samples within each genotype. Genes with fewer than 10 total counts across the six samples in each comparison were excluded. Differentially expressed genes with large effect sizes were defined by a Benjamini-Hochberg-adjusted P value below 0.01 and an absolute log2 fold change of at least 2. LPS-responsive genes were identified by comparing LPS-treated and untreated samples within each genotype. Genes meeting the differential expression criteria in one genotype but not the other were classified as genotype-restricted LPS-responsive genes.

### Pathway enrichment analysis

Functional enrichment was assessed using Gene Ontology Biological Process (GO BP) (*72*) and Kyoto Encyclopedia of Genes and Genomes (KEGG) pathway annotations (*73*). Preranked gene set enrichment analysis (GSEA) was performed using the fgsea package (v1.32.2) (*74*) on ranked differential-expression results. Gene sets containing 10-500 genes were evaluated, and enriched pathways were identified using a Benjamini-Hochberg-adjusted P value below 0.05. Enrichment direction was determined by the normalized enrichment score (NES), with redundant pathways consolidated based on gene-set similarity.

### Cell-cell communication analysis

Cell-cell communication was inferred using the CellChat package (v2.1.2) (*75*) and the mouse ligand-receptor database (CellChatDB.mouse) independently for each genotype-treatment group. Annotated cell populations containing fewer than 20 cells across each genotype-treatment group were excluded. Communication probabilities were estimated using a 10% truncated mean (computeCommunProb, trim = 0.1) without population-size weighting. Differential ligand-receptor communication between WT and *Gpr65*^−/−^ LPS-treated cells was calculated from inferred probability differences *Gpr65^-/-^* minus WT). *Il10*-associated interactions were aggregated by sender-receiver cell-type pairs and visualized as directed chord diagrams using circlize (*76*).

### Diffusion-map analysis

Diffusion-map analysis was performed using the destiny R package (v3.16.0) (*77*) to characterize transcriptional heterogeneity among annotated peritoneal macrophage populations. RNA counts were log-normalized, and up to 3,000 highly variable genes were selected, excluding zero-variance genes. Diffusion maps were generated using DiffusionMap (n_eigs = 10), with the first two components (DC1 and DC2) used for visualization. Genes associated with DC2 were identified using Spearman rank correlations between normalized expression and diffusion coordinates, with Benjamini-Hochberg correction. Selected transcriptional signatures were scored using the mean log-normalized expression of their constituent genes and visualized across the diffusion embedding. Genotype-associated differences were compared using per-cell signature scores and Wilcoxon rank-sum tests.

### Software

Raw sequencing data were processed using Cell Ranger (v9.0.1). Subsequent analyses were conducted in R (v4.4.3) using Seurat (v5.5.0), DESeq2(v1.46.0), fgsea (v1.32.2), CellChat (v2.1.2), destiny (v3.16.0), and supporting packages including Matrix (v1.7.4), dplyr (v1.2.1), tibble (v3.3.1), readr (v2.2.0), stringr (v1.6.0), future (v1.69.0), ggplot2 (v3.5.2) (*78*), patchwork (v1.3.2), pheatmap (v1.0.13), ComplexHeatmap (v2.22.0)(*79*), circlize (v0.4.18), grid (v4.4.3), viridisLite (v0.4.3), and scales (v1.4.0).

### Metabolic and translational assays

*In vitro*, cells were plated at 100,000-150,000 cells per well in a tissue-culture treated flat-bottom 96 well plate for 24 hours and subsequently incubated with OP-Puromycin at 10 µM (added to the existing culture medium) for 30 minutes at 37°C. Cells that did not receive OP-Puro served as negative control for background fluorescence. Cells that were pre-treated with protein synthesis inhibitor Harringtonine (2 µg/mL) for 15 minutes before OP-Puro addition served as non-translation control. Following labelling, cells were washed with PBS-BSA and transferred to a round-bottom 96-well plate for flow cytometric staining. Cells were incubated with Fc-blocking reagent for 5 minutes on ice, followed by staining with anti-CD3-FITC, anti-TCRγδ-PE, and anti-TCRβ-PE-Cy7 antibodies (each at 1:400 dilution) for 30 min on ice.

*In vivo*, at four hours after LPS administration (i.p), mice received OP-Puro (10µL/body weight from 20mM stock in DMSO; i.p.) and were euthanized one hour later. Following euthanasia, tissues of interest were collected and processed into single-cell suspensions. Cells were stained with fluorophore-conjugated antibodies (each at 1:400 dilution) to identify myeloid or lymphoid populations. For myeloid immunophenotyping, cells were stained with anti-CD11b-Pacific Blue, anti-Ly6C-PerCP-Cy5.5, anti-Ly6G-BV605, anti-F4/80-APC-Cy7, and anti-MHC class II-FITC. For lymphoid immunophenotyping, cells were stained with anti-CD11b-PB, anti-CD3-FITC, anti-TCRαβ-PE-Cy7, anti-TCRγδ-PE, and anti-NK1.1-PerCP-Cy5.5.

Cells were washed with PBS-BSA buffer and fixed with Click-iT fixative (Thermofisher; C10634) for 15 minutes at RT. Following fixation, cells were washed and incubated with 20 µL of permeabilization buffer (Thermofisher; C10634) diluted in PBS-BSA buffer for 15 min at RT. OP-Puro incorporation was detected using 30 µL of Click-iT reaction mixture per well, with incubation for 30 min at RT. OP-Puro incorporation was detected using an Alexa Fluor 647 click-chemistry reaction. Flow cytometry data were acquired on LSRII Analyzers (BD Biosciences) and then analyzed with the FlowJo program.

### Statistical Analysis

All data, except scRNA-seq data, were analyzed in Prism (GraphPad, Boston, MA) and presented as mean ± SEM. Unless otherwise indicated, statistical significance was assessed using two-tailed unpaired Welch’s t-test. P values less than 0.05 were considered significant. Survival curves were compared using the log-rank (Mantel-Cox) test.

## Acknowledgements

We thank the Medzhitov lab and the Zhou lab members for discussions and insights on this project, C. Annicelli, and S. Cronin for supporting the animal colony. We thank R. Jackson, I. Zanoni, J. Kagan for comments on this manuscript.

## Author contributions

Conceptualization: SH, RM, XZ; Methodology and Investigation: SH, JC, CK, SW, DL, JDC, ZZ, DA, MJ, JL, VH, BB, EK, CZ, XZ; Visualization: SH, JC, CK; Funding acquisition and project administration: JOM, EM, SS, RM, XZ; Supervision: RM, XZ; Writing – original draft: SH, JC, CK, RM, XZ; Writing – review & editing: SH, JC, CK, RM, XZ.

## Competing interests

The authors declare that they have no competing interests.

Data, code, and materials availability: All materials generated in this study, original codes and any additional information required to reanalyze the data in this manuscript will be available upon reasonable request to XZ. All genomic data will be deposited on the NCBI Gene Expression Omnibus.

## Supplementary Figures

**Fig. S1.**
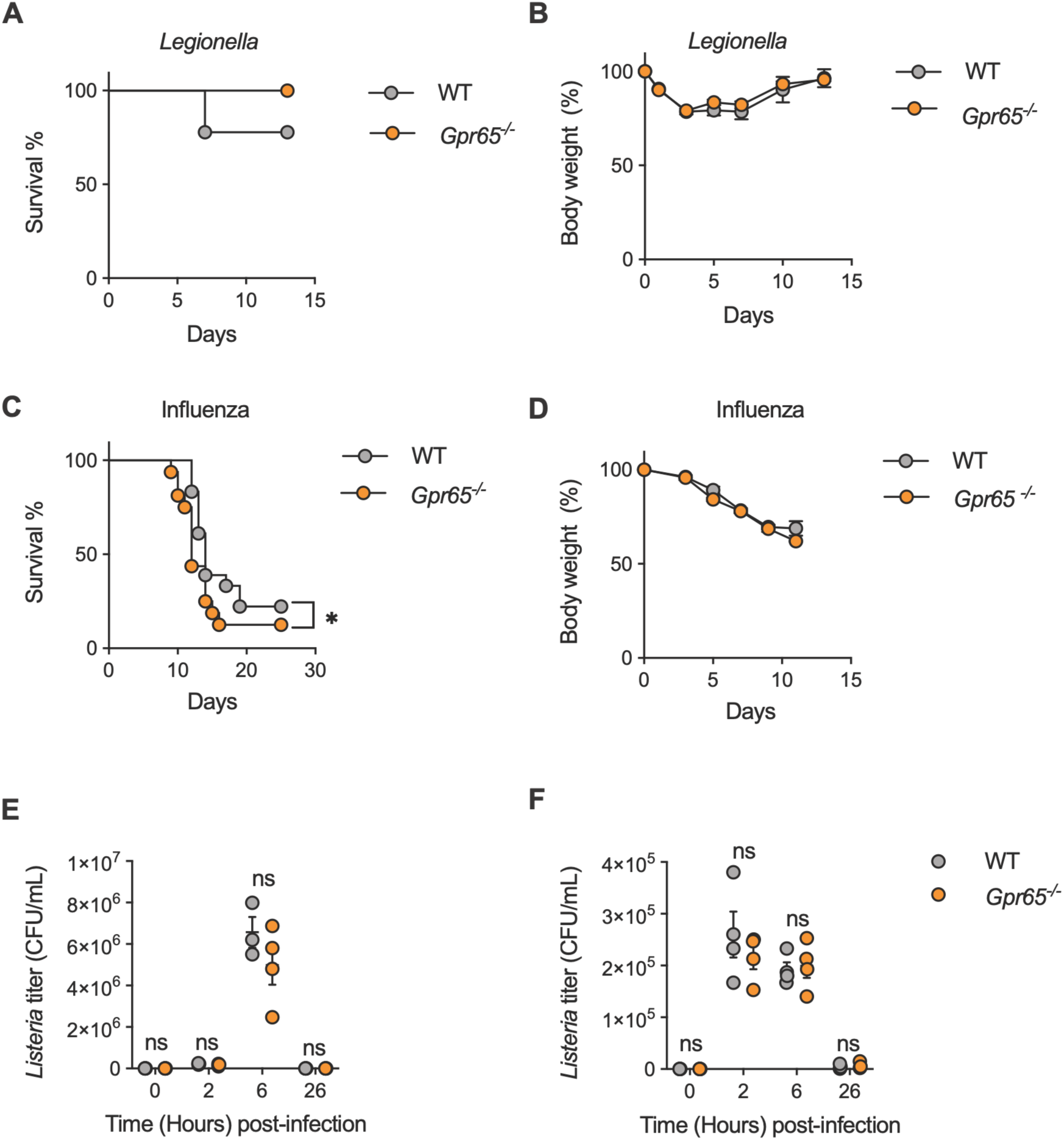
GPR65 regulates host response to infections. (A) Animal survival (n=9) and (B) body weight of WT and *Gpr65^-/-^* mice infected with *Legionella pneumophila* (2.5x10^7^ CFU i.t.). (C) Survival and (D) body weight of WT (n=12) and *Gpr65^-/-^* (n=11) female mice infected with Influenza virus (400-600 PFU, i.t.). (E) CFU in BMDMs post-infection with WT *L. monocytogenes* (M.O.I of 1) (F) CFU in BMDMs post-infection with *ΔLLO L. monocytogenes* (M.O.I of 1).

**Fig. S2.**
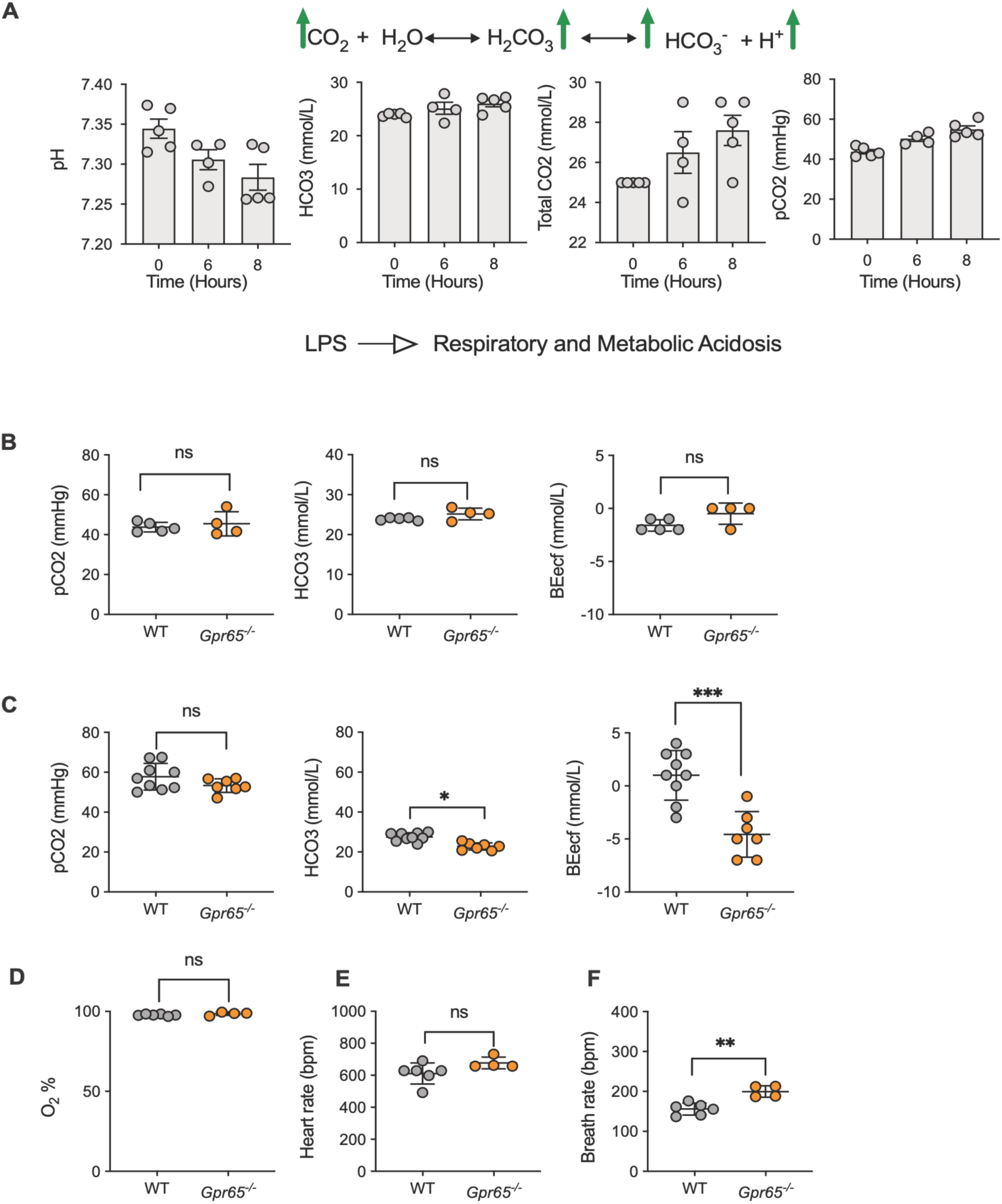
GPR65 deficiency alters physiological response to endotoxemia. (A) Blood gas measurements in WT mice injected LPS (10 mg/Kg: i.p.). (B) Blood gas measurements at baseline in WT and *Gpr65^-/-^* mice (n=4-5) (C) Blood gas measurements at 8 hours post-LPS (10 mg/Kg; i.p.) injections in WT and *Gpr65^-/-^* mice (n=10). (D) Oxygen saturation, (E) heart rate, and (F) breath rate in WT and *Gpr65^-/-^* mice 6 hours post-LPS (10 mg/Kg; i.p.) injections (n=4-6). *pCO2: partial pressure of carbon dioxide; HCO3: bicarbonate; BEₑcf, base excess of extracellular fluid

**Fig. S3.**
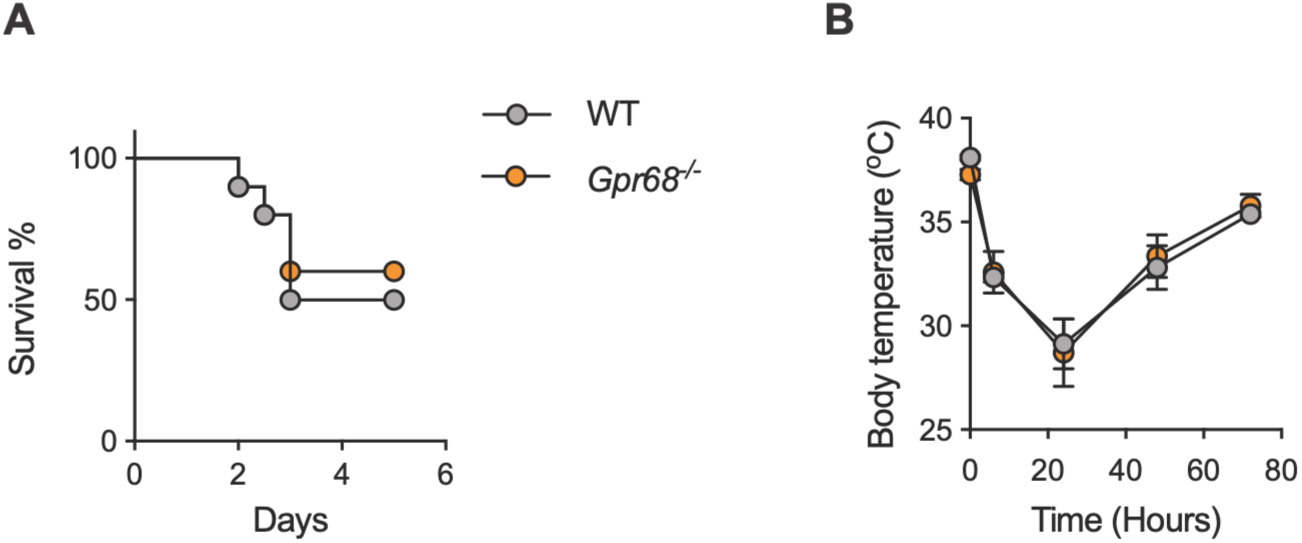
GPR68 does not alter susceptibility to endotoxemia. (A) Animal survival and (B) body temperature of WT and *Gpr68^-/-^* mice injected with LPS (10 mg/Kg i.p.) (n=10).

**Fig. S4.**
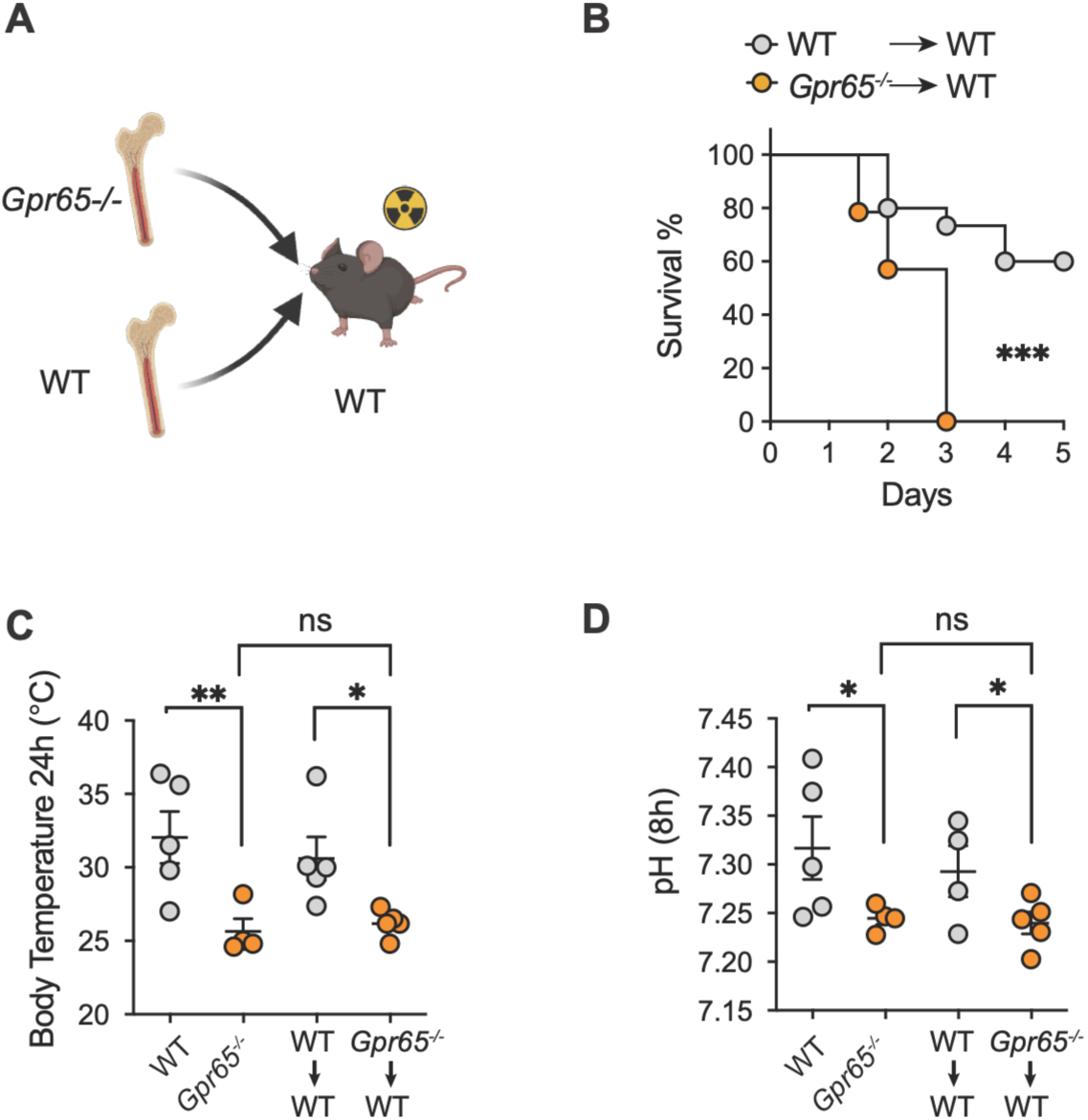
Hematopoietic GPR65 regulates host response to endotoxemia. (A) A diagram of bone marrow chimera. (B) Animal survival (n=14-15), (C) body temperature, and (D) blood pH 8 hours post-LPS injection of chimera with WT hosts and WT or *Gpr65^-/-^* donors.

**Fig. S5.**
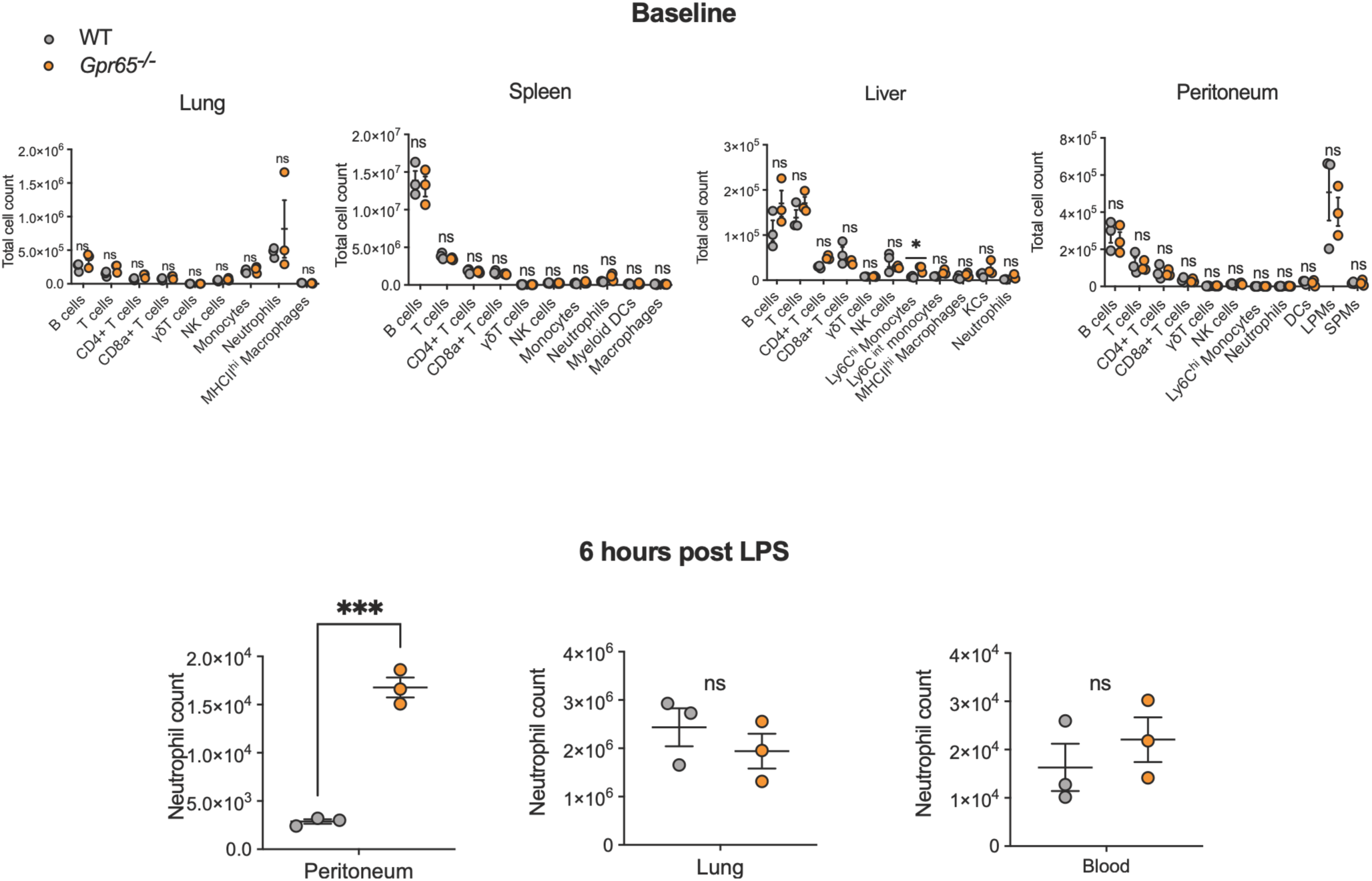
Immune cell profiling in various tissues at baseline and post-LPS challenge. Lymphoid and myeloid immune profiling in tissues of WT and *Gpr65^-/-^* male mice at baseline, 6 hours post-LPS (n=3 per condition; 12.5 mg/Kg i.p.). * LPMs: large peritoneal macrophages; SPMs: small peritoneal macrophages; DCs: dendritic cells; NK: Natural killer cell; γδT: Gamma delta T cells.

**Fig. S6.**
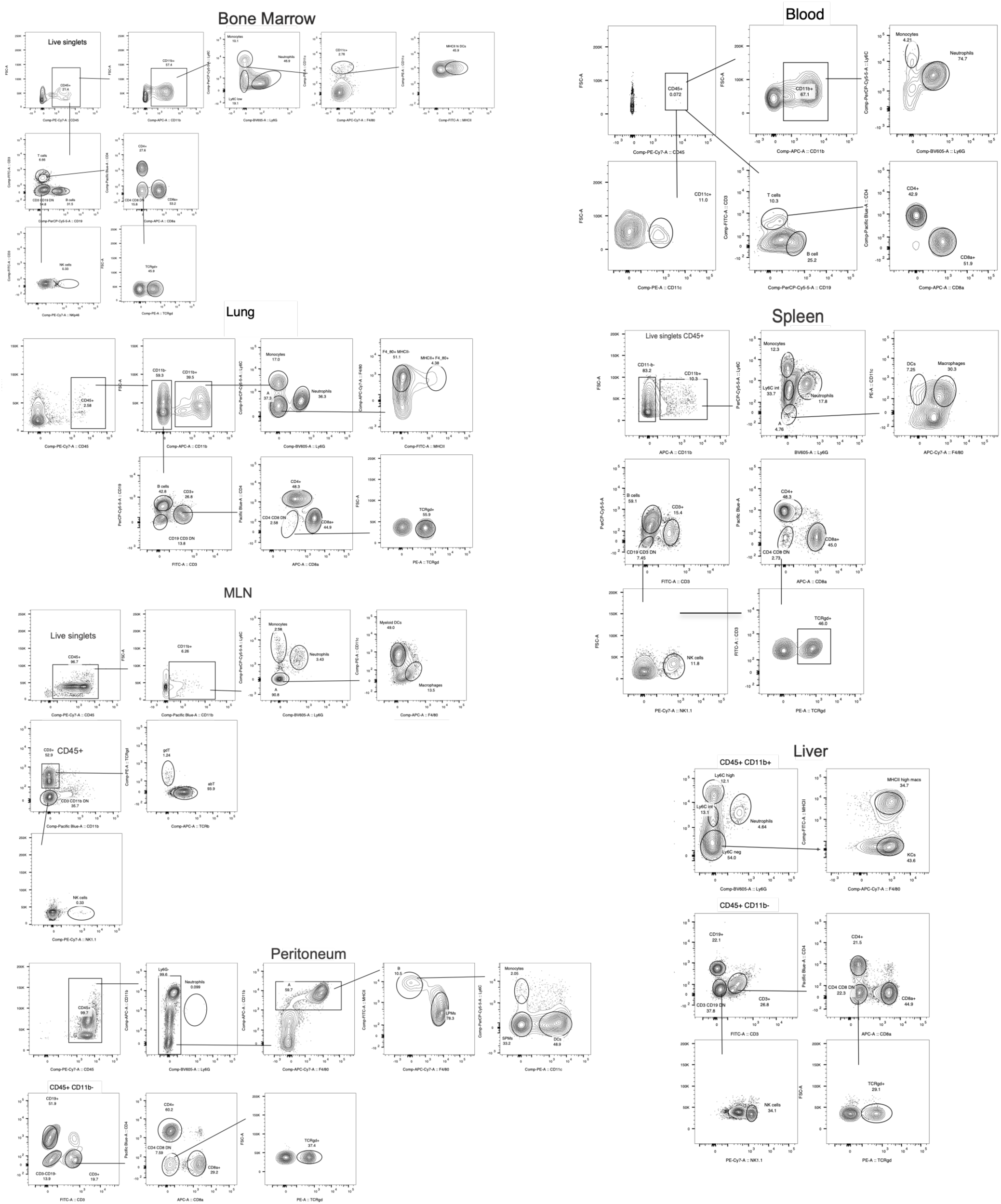
Gating strategy for immune cell profiling in various tissues. Gating strategy for lymphoid and myeloid immune profiling from Fig S5.

**Fig. S7.**
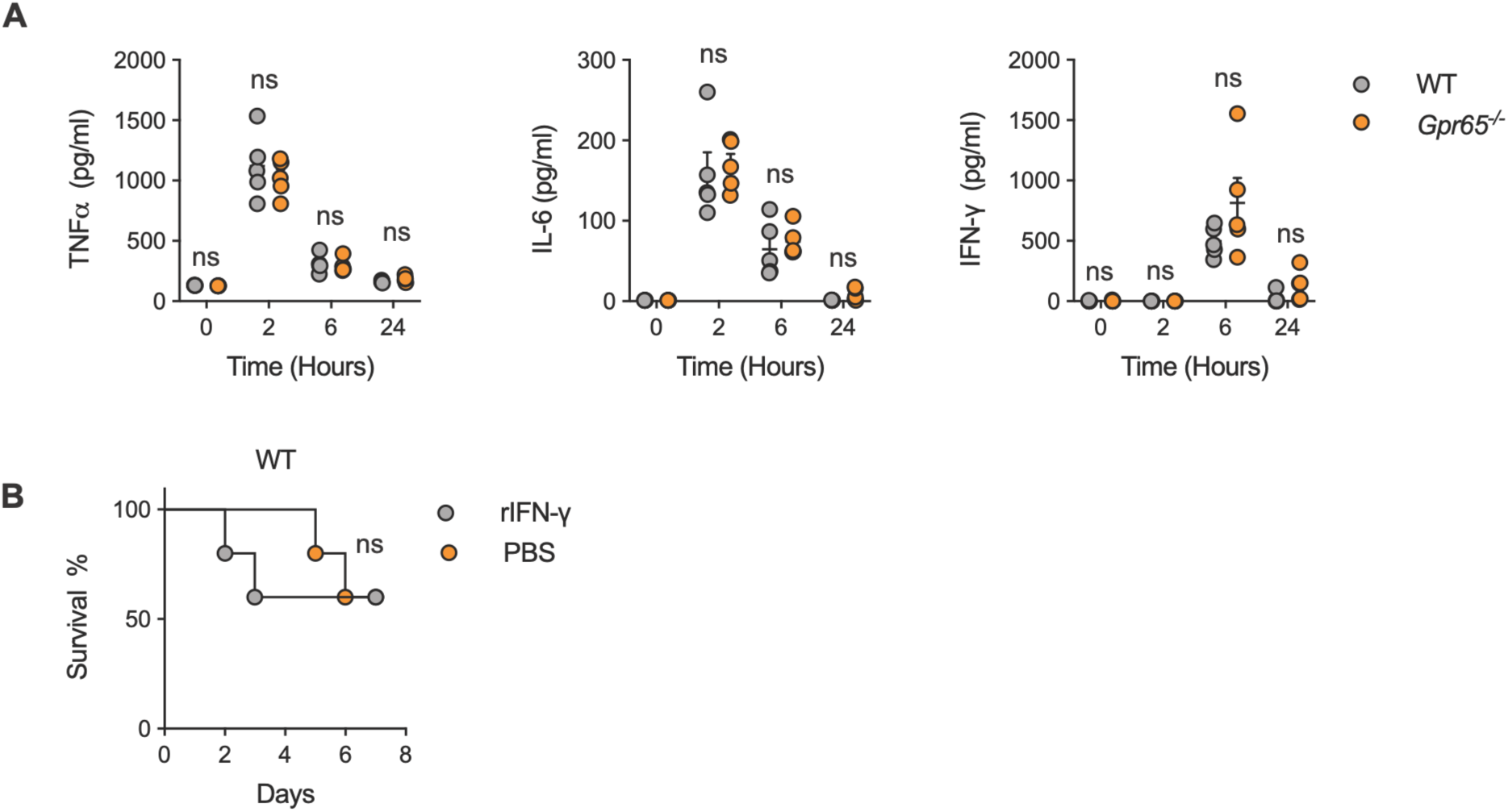
GPR65 deficiency does not alter systemic TNFα, IL-6, or IFN-γ levels to endotoxemia. (A) Serum TNFα, IL-6 and IFNγ measured at various timepoints in WT and *Gpr65^-/-^* mice injected with LPS 10 mg/Kg; i.p. (n=5). (B) Survival of WT mice injected with LPS (10 mg/Kg; i.p.) and rIFN-γ (1μg) (n=5).

**Fig. S8.**
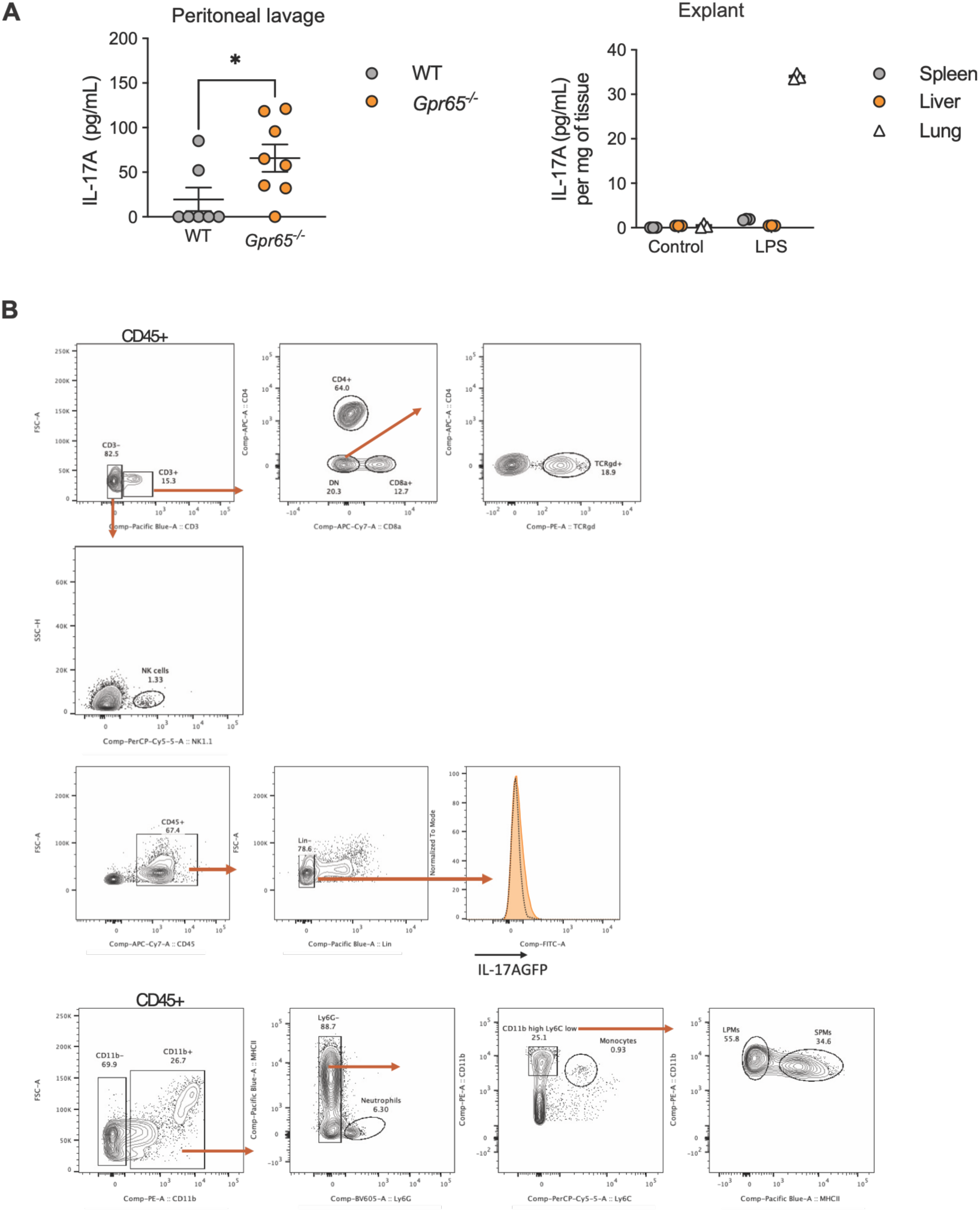
GPR65 deficiency enhances IL-17A levels post-LPS challenge. (A) IL-17A in peritoneal lavage of WT and *Gpr65^-/-^* mice at 6 hours post-LPS (12.5 mg/Kg i.p.; n=8) and in supernatants of *Gpr65^-/-^* ex vivo tissue explants 24 hours post-LPS treatment (500 ng/mL; n=3 biological replicates). (B) Flow cytometry analysis for Figure 2I.

**Fig. S9.**
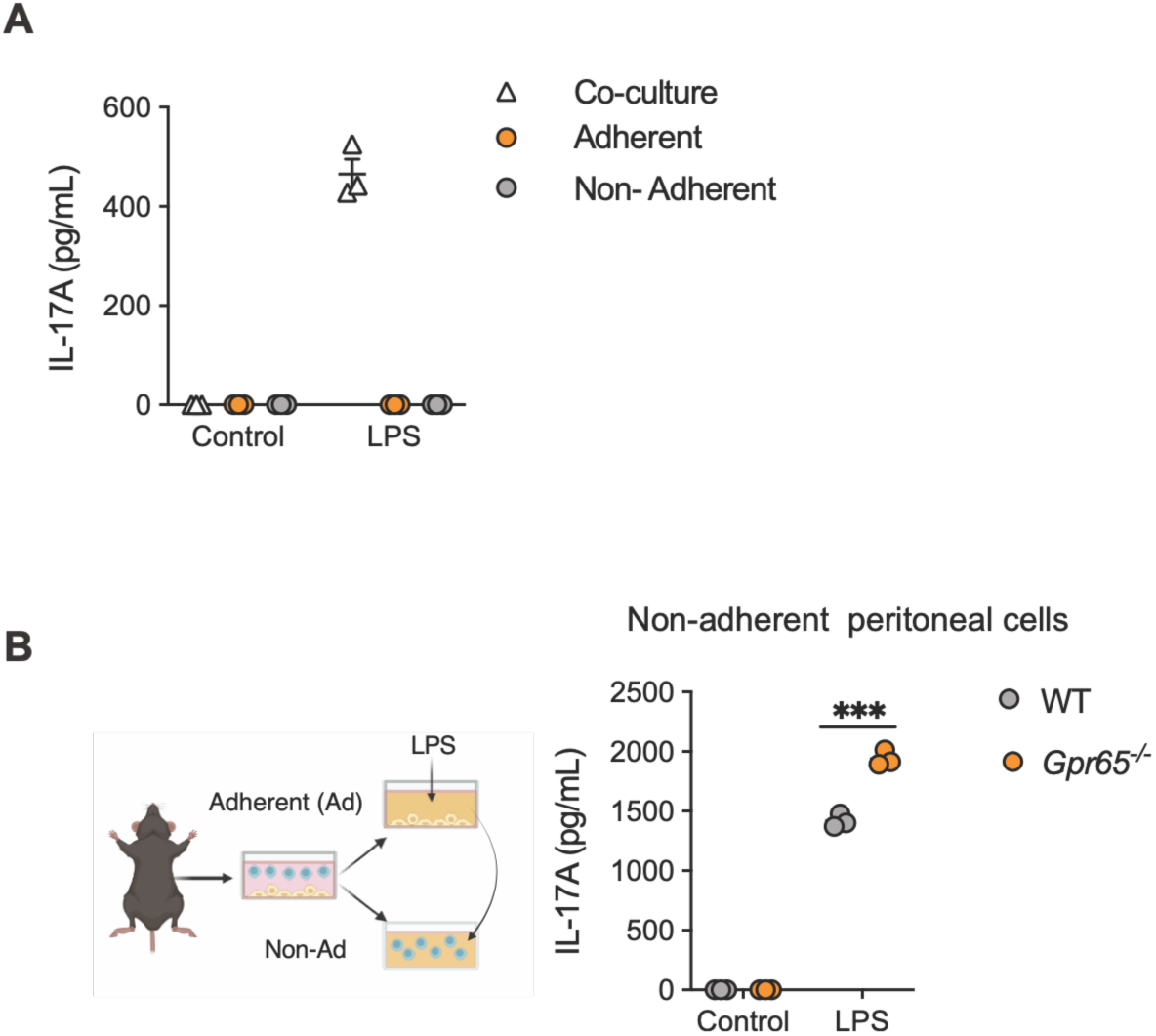
Soluble factors derived from peritoneal adherent cells mediate LPS-induced IL-17A production by non-adherent cells. (A) Supernatant IL-17A measured at 24 hours post-LPS (1 μg/mL) stimulation in *Gpr65^-/-^* peritoneal cells separated as adherent, non-adherent, or co-cultured cells. (B) IL-17A from supernatant transfer experiment. 24-hour LPS-stimulated supernatants of WT or *Gpr65^-/-^* peritoneal adherent cells were transferred to WT or *Gpr65^-/-^* peritoneal non-adherent cells, respectively, for 24 hours. (n=3; each replicate is pooled from 2-3 mice).

**Fig. S10.**
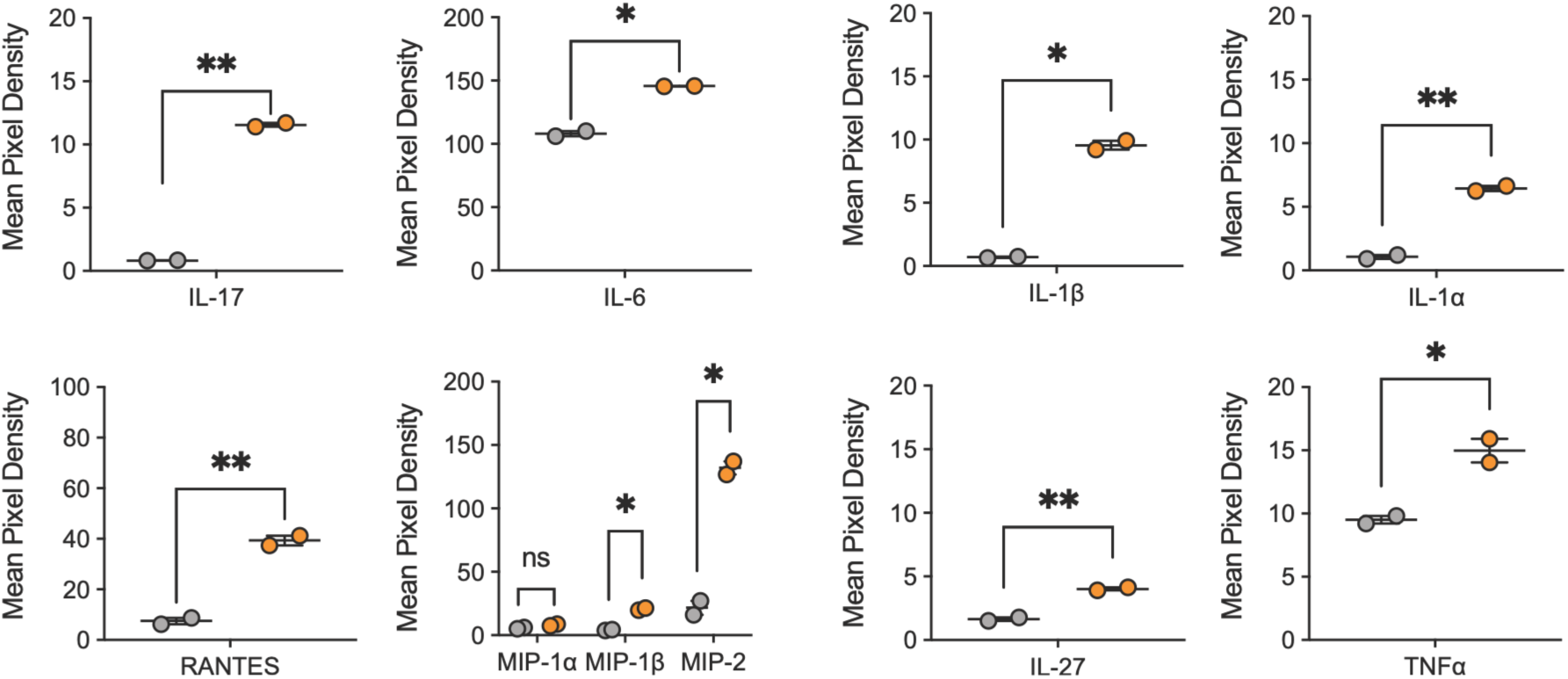
GPR65 deficiency alters the expression of peritoneal inflammatory cytokines and chemokines post-LPS challenge. Pixel density quantification for the most differentially significant cytokines and chemokines in peritoneal lavage fluid of WT and *Gpr65^-/-^* mice treated with LPS (12.5 mg/Kg; i.p.) for 6 hours (n=3; every dot is a technical replicate).

**Fig. S11.**
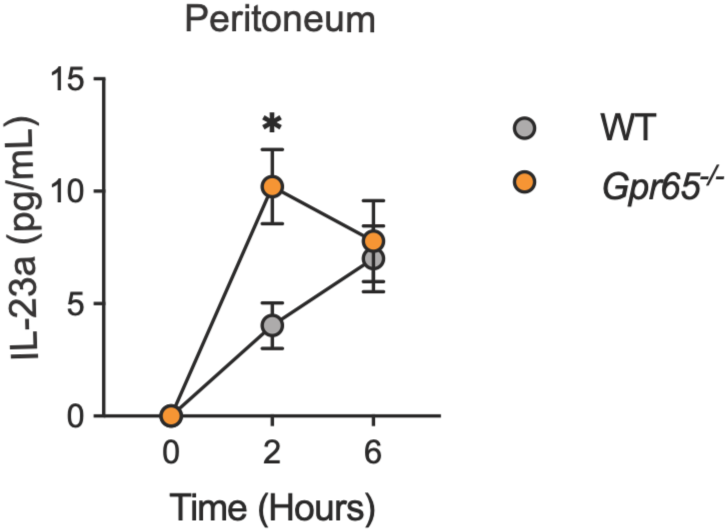
GPR65 deficiency elevates peritoneal IL-23 levels post-LPS challenge. Cytokine expression in the peritoneal lavage of WT and *Gpr65^-/-^* mice treated with LPS (12.5 mg/Kg i.p.; n=3).

**Fig. S12.**
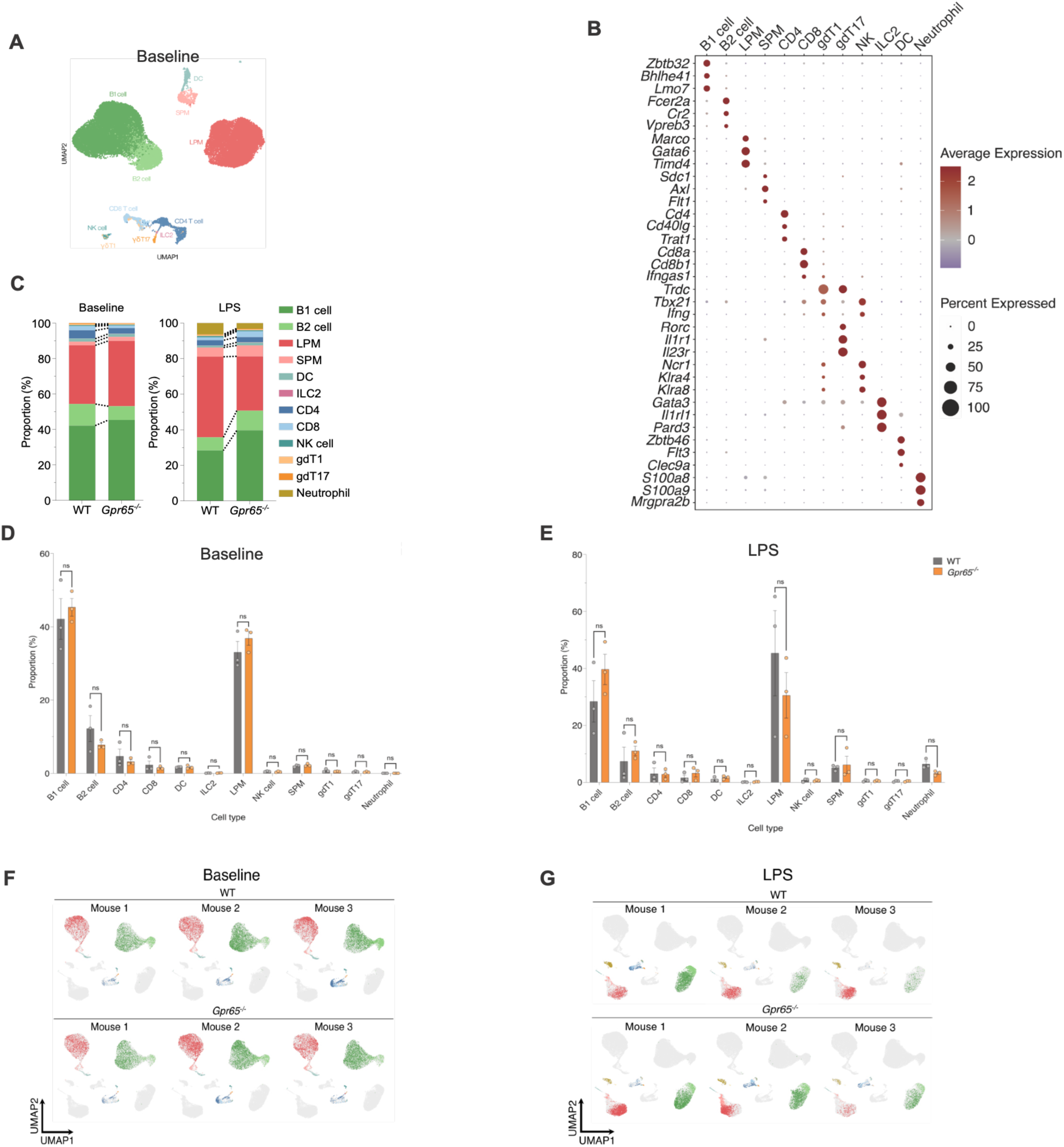
Single-cell RNA sequencing reveals changes in peritoneal immune cell composition following LPS challenge in *Gpr65^-/-^* mice. (A) ScRNA-seq analysis of peritoneal cells at baseline (n=3 per genotype per condition). (B) ScRNA-seq dot plot of select genes in different cell types. (C) Abundance of immune subsets from WT and *Gpr65^-/-^* mice at baseline and 6 hours post-LPS challenge (12.5 mg/Kg, i.p.; n=3 mice per genotype per condition). (D-E) ScRNA-seq bar graph of peritoneal immune subset percentage at baseline (D) or 6 hours post-LPS challenge (E). (F-G) ScRNA-seq UMAP analysis of cell subsets in each mouse at baseline (F) and 6 hours post-LPS challenge(G). 3 mice per group were combined with cell hashing for scRNA-seq library generation.

**Fig. S13.**
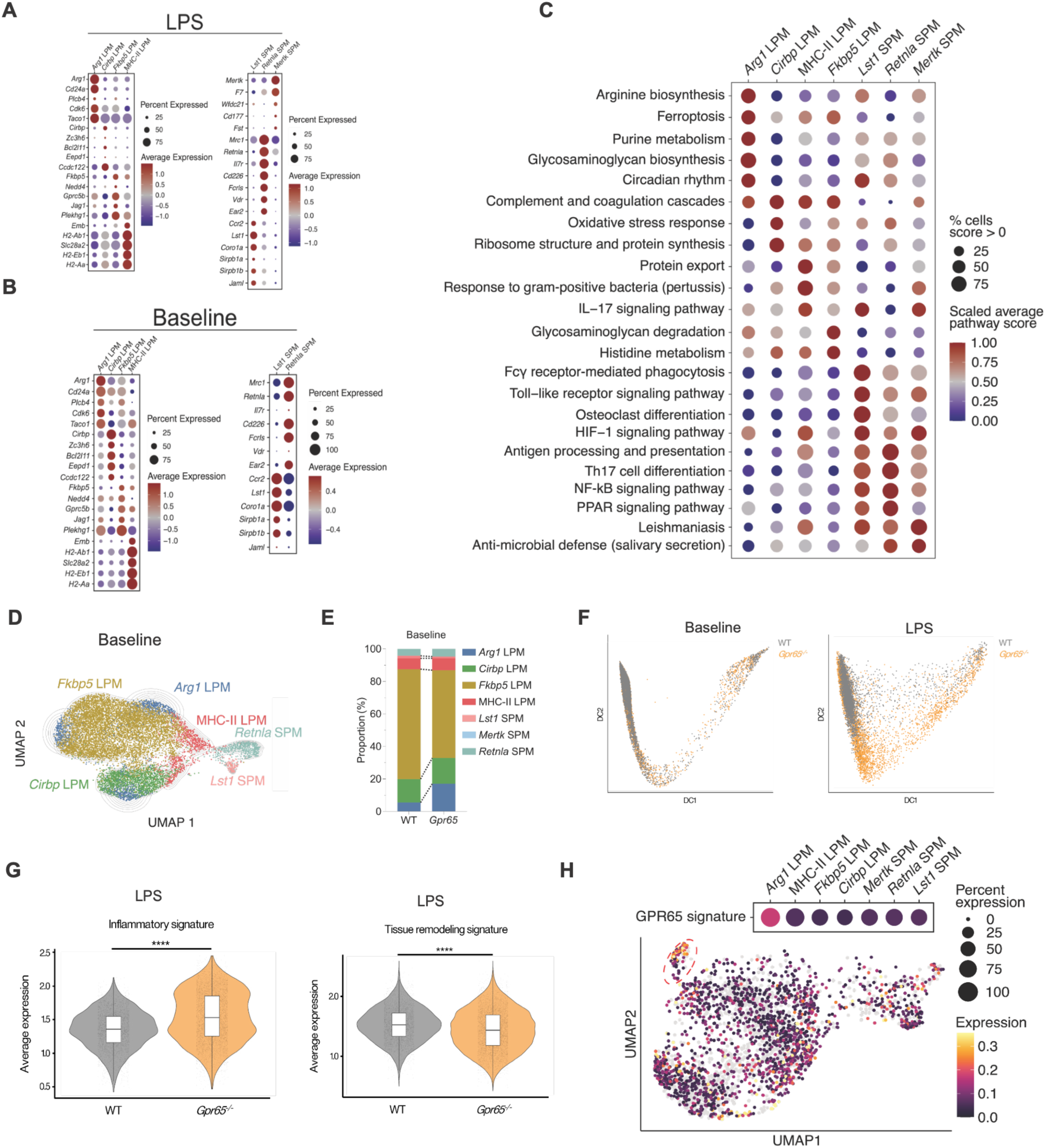
GPR65 deficiency alters peritoneal macrophage states and inflammatory programs during endotoxemia. (A-B) ScRNA-seq dot plot of select macrophage subset-specific markers 6 hours post-LPS challenge (A) and at baseline (B). (C) Gene set enrichment analysis for peritoneal macrophages 6 hours post-LPS challenge. (D-E) ScRNA-Seq UMAP analysis (D) and bar graphs (E) of peritoneal macrophage subsets at baseline. (F) ScRNA-seq diffusion analysis of large and small peritoneal macrophages at baseline and 6 hours post-LPS challenge. (G) ScRNA-seq violin plots of inflammatory and tissue remodeling signatures in small and large peritoneal macrophages 6 hours post-LPS challenge. Signature scores were calculated with mean normalized expression of genes per cell. Statistical significance was calculated using a two-sided Wilcoxon rank-sum test on individual-cell signature scores. (H) ScRNA-Seq UMAP analysis for *Gpr65* in WT peritoneal macrophage subsets 6 hours post-LPS challenge.

**Fig. S14.**
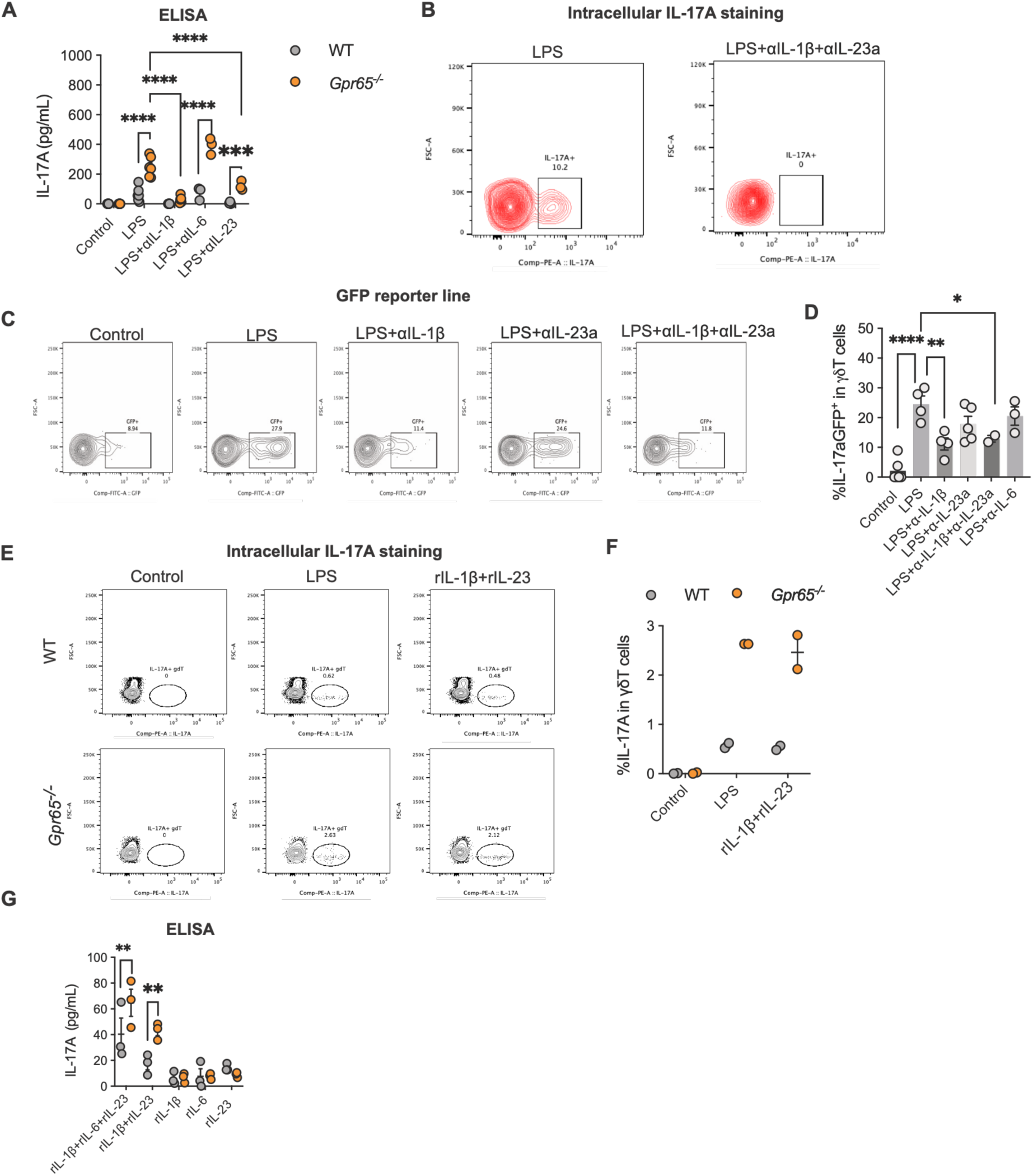
GPR65 deficiency enhances IL-17A production by γδT cells in response to inflammatory cytokines. (A) Supernatant IL-17A expression in WT and *Gpr65^-/-^* peritoneal cells treated with LPS+/- cytokine-neutralizing antibodies (2 μg/mL per antibody) for 21 hours. (B) Flow cytometry analysis of intracellular IL-17A expression in peritoneal γδT cells from *Gpr65^-/-^ mice* treated with LPS (12 mg/Kg; i.p.) +/- (2 μg/mL) αIL-23a+αIL-1β neutralizing antibodies. (C-D) Flow cytometry analysis (C) and quantification (D) for IL-17AGFP expression in *Il17a^-ires-gfp^ Gpr65^-/-^* peritoneal γδT cells treated with PBS or 1 μg/mL LPS +/- 2 μg/mL cytokine-neutralizing antibodies (n=3-5). (E-F) Flow cytometry analysis (E) and (F) quantification for intracellular IL-17A expression in γδT cells of WT and *Gpr65^-/-^* peritoneal exudates treated with 1 μg/mL LPS or 10 ng/mL of rIL-1β+rIL-23 for 3 hours followed by BFA for 2 hours (n=2; each replicate is a pool of 2-3 mice). (G) Supernatant IL-17A expression in WT and *Gpr65^-/-^* peritoneal cells treated with different cytokine combinations (10 ng/mL per cytokine) for 17 hours (n=3).

**Fig. S15.**
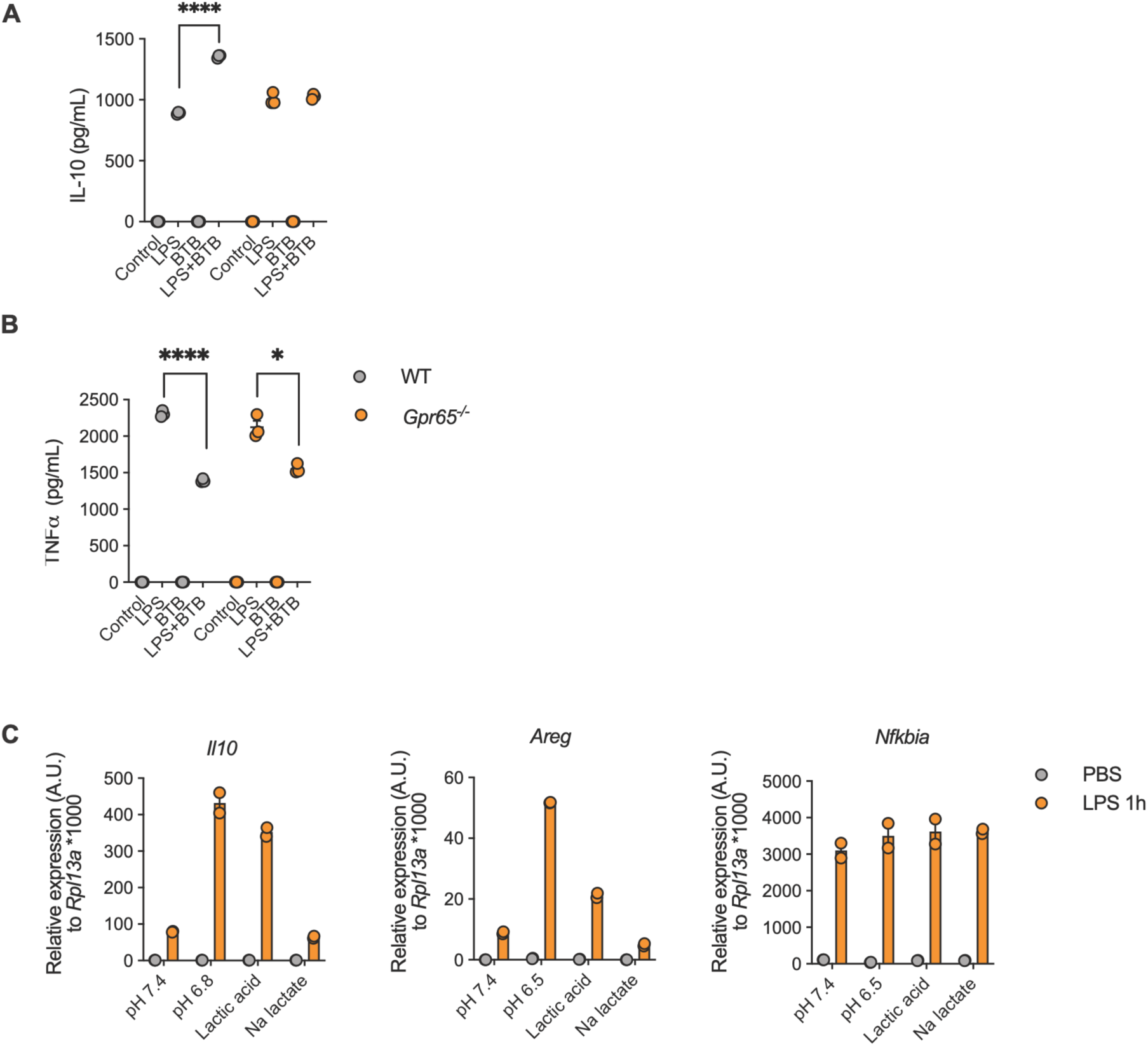
GPR65 promotes early IL-10 responses in macrophages under inflammatory and acidic conditions. (A) Supernatant IL-10 expression in BMDMs stimulated with LPS (10 ng/mL), BTB (30μM) for 3 hours. (n=3; each replicate is pooled from 3 mice). (B) Supernatant TNFα expression in WT and *Gpr65^-/-^* BMDMs treated with 10 ng/mL LPS, BTB09089 30 μM for 3 hours. (C) *Il10, Areg* and *Nfkbia* expression in WT BMDMs treated with PBS or 10 ng/mL LPS in media pH 7.4, media pH 6.5, 20mM lactic acid, 20mM sodium lactate for one hour.

**Fig. S16.**
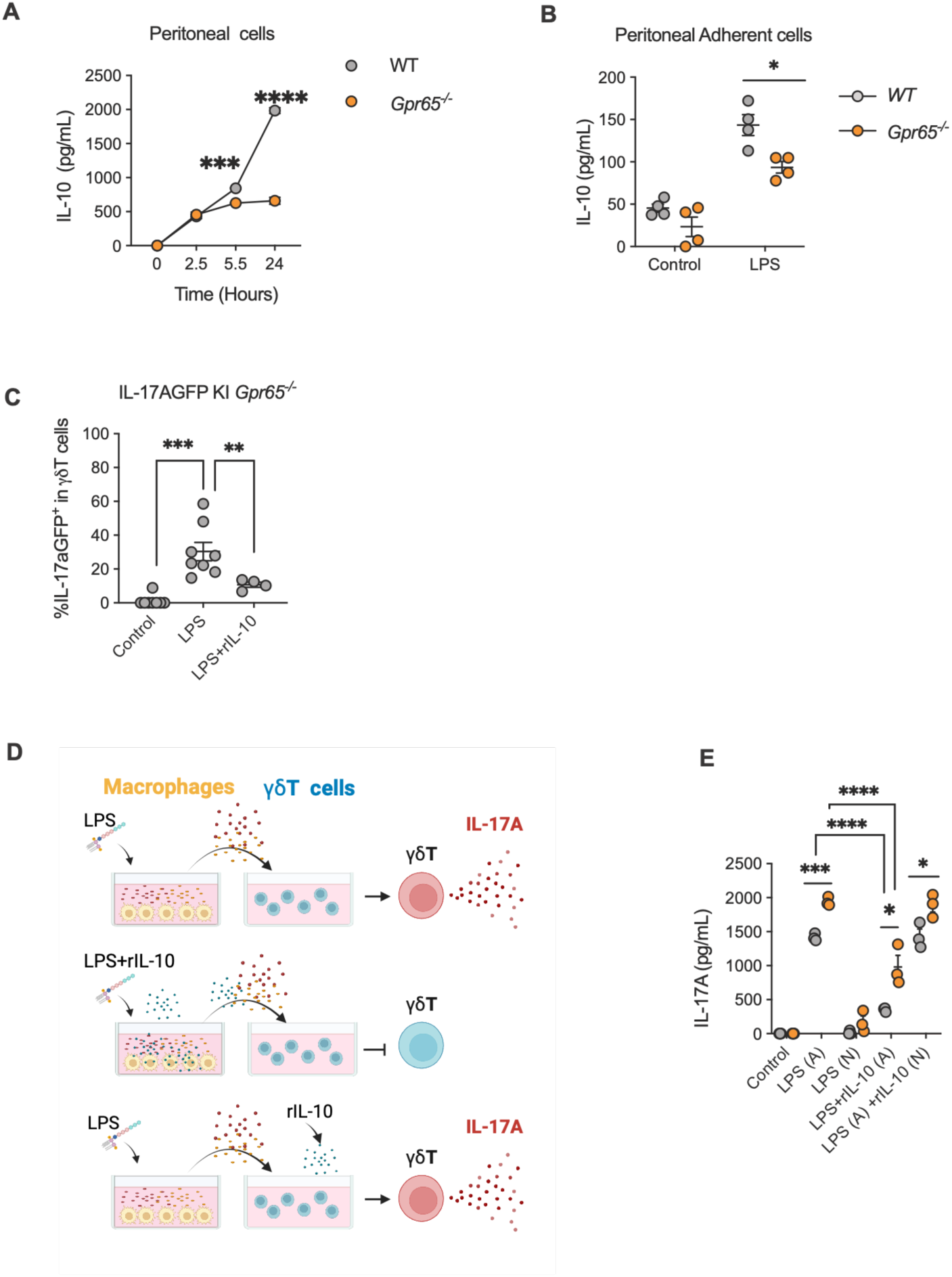
Macrophage-derived IL-10 suppresses γδT cell IL-17A responses during inflammation. (A) Supernatant IL-10 expression in WT and *Gpr65^-/-^* peritoneal cells treated with 1 μg/mL LPS. (B) Supernatant IL-10 expression in WT and *Gpr65^-/-^* peritoneal adherent cells treated with 100 ng/mL LPS for 3 hours. (n=4; each replicate is pooled from 3 mice). (C) GFP+ γδT cells in peritoneal cells of *Il17A^-ires-gfp^ Gpr65^-/-^* mice, stimulated with 1 μg/mL LPS and 20 ng/mL IL-10 for 24 hours *in vitro*. (n=4-8; Data is pooled from a minimum of 2 experiments). (D) A diagram of medium transfer for γδT cells, and (E) IL-17A cytokine from non-adherent cells after receiving conditioned medium for 24 hours. Conditioned medium was collected after 24 hours of indicated stimulations. N, non-adherent peritoneal cells; A, adherent peritoneal cells; 100 ng/mL LPS, 20 ng/mL rIL-10.

**Fig. S17.**
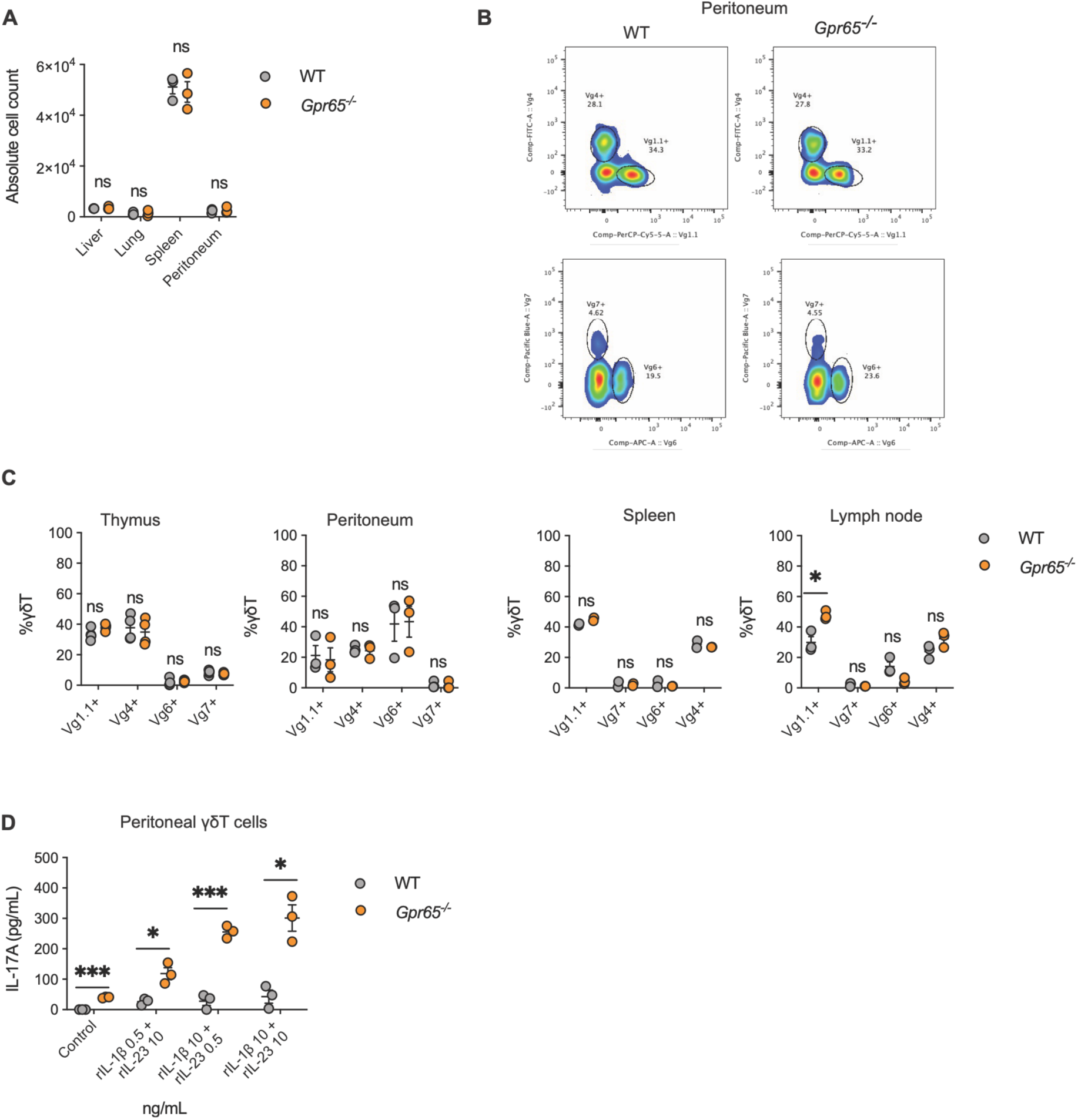
GPR65 deficiency alters γδT cell cytokine responsiveness without affecting baseline abundance or subset composition. (A) Baseline γδT cell counts in various tissues of WT and *Gpr65^-/-^* mice (n=3). (B) Flow cytometry analysis for baseline peritoneal γδT cell subsets. (C) Baseline proportions of γδT cell subsets in tissues of WT and *Gpr65^-/-^* mice (n=3). (D) Supernatant IL-17A measured at 24 hours in WT and *Gpr65^-/-^* expanded peritoneal γδT cells (day 10) treated with rIL-1β and rIL-23 at different doses (ng/mL).

**Fig. S18.**
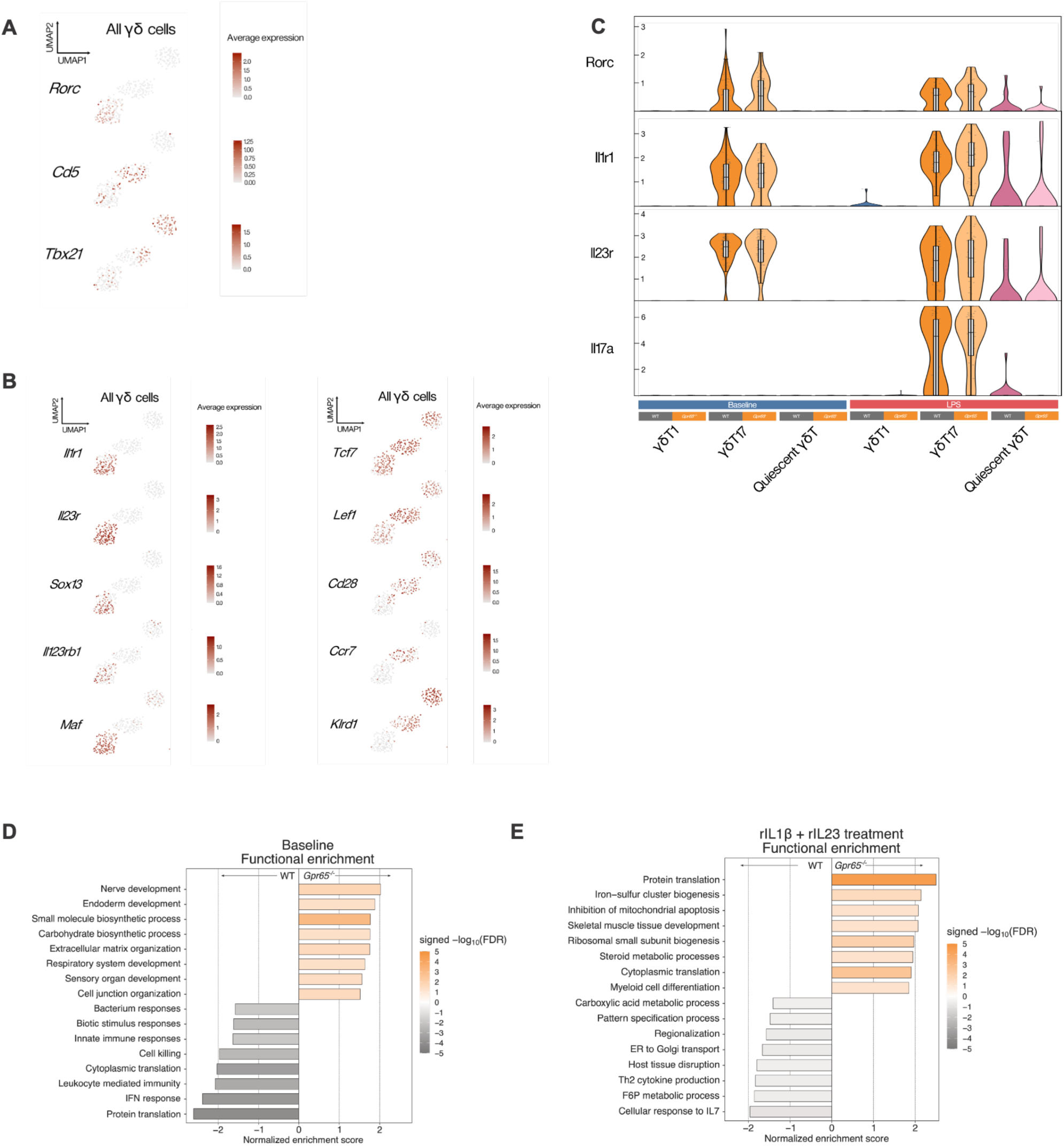
GPR65 deficiency alters γδT cell transcriptional programs associated with IL-17A production and cytokine responsiveness. (A) ScRNA-seq UMAP analysis of γδT cell-specific markers. (B) ScRNA-seq UMAP analysis of γδT subset-specific markers. (C) Violin plot representation of *Rorc*, *Il17a*, *Il23r*, and *Il1r1* expression across annotated peritoneal γδT cell subset. (D-E) Gene set enrichment analysis of expanded peritoneal γδT cells (day 8) from WT and *Gpr65^-/-^* mice untreated (D) or treated (E) with rIL-1β and rIL-23 (10 ng/mL) for 24 hours. (n=2; pooled from two mice per genotype).

**Fig. S19.**
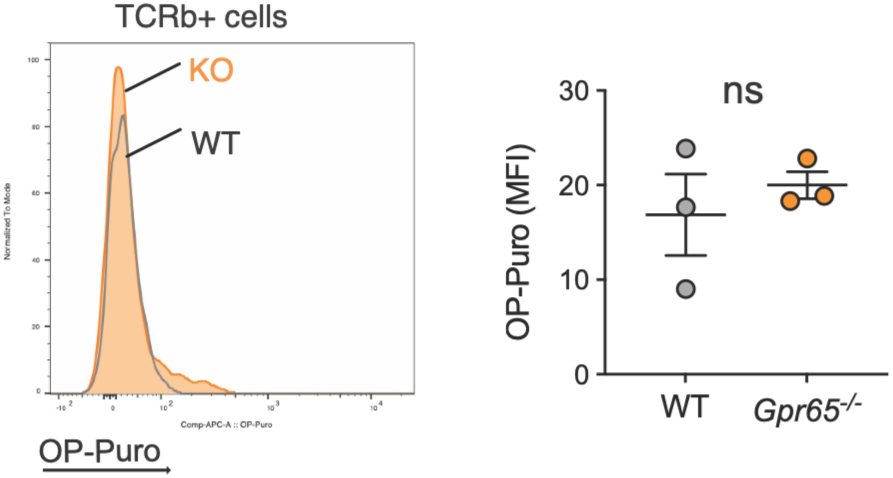
GPR65 deficiency enhances protein synthesis in T cells during endotoxemia. Flow cytometry analysis and quantification of OP-Puro uptake in peritoneal TCRβ+ T cells of WT and *Gpr65^-/-^* mice injected with LPS (15 mg/Kg, i.p.) for 5 hours.

**Table S1.**
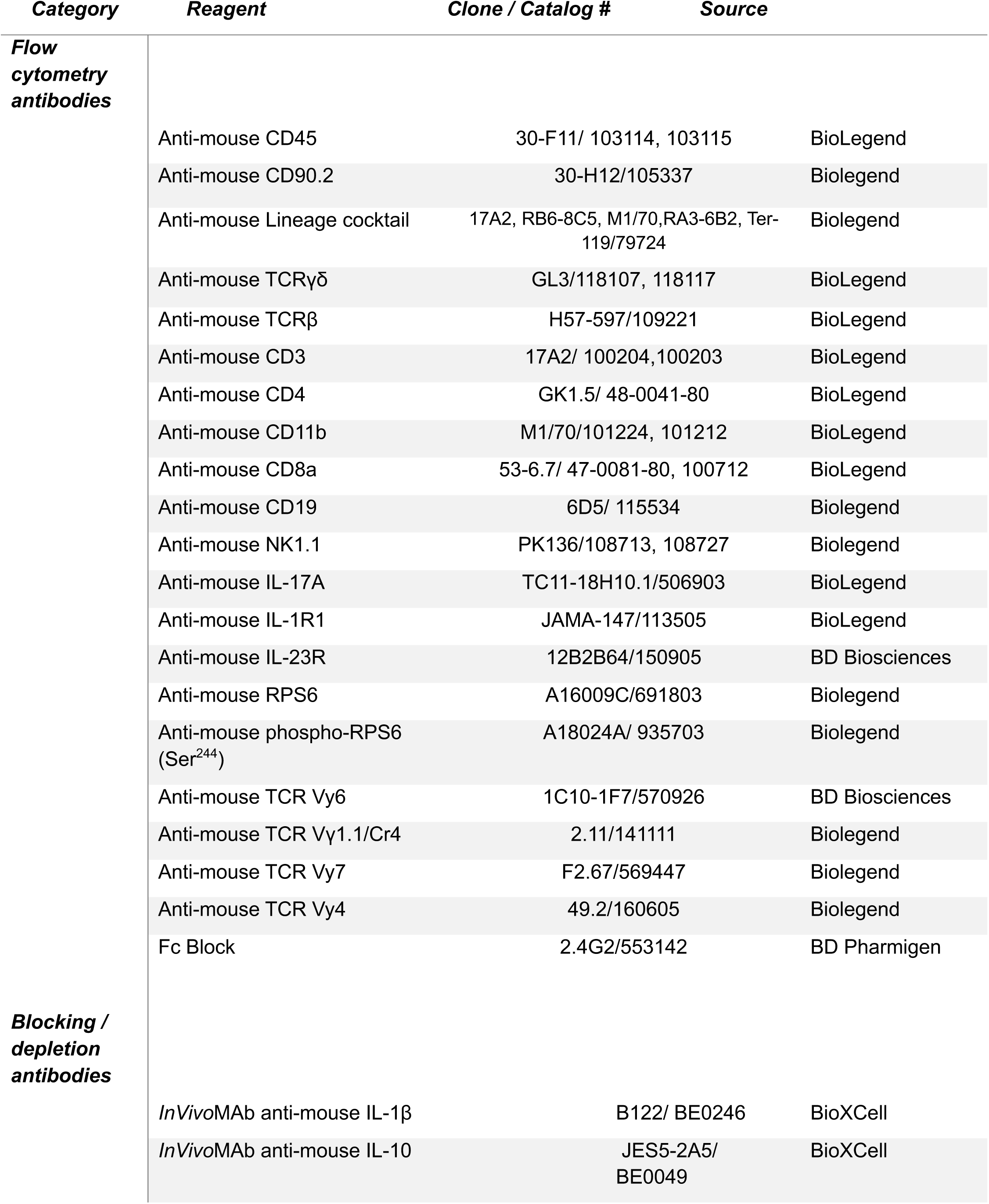
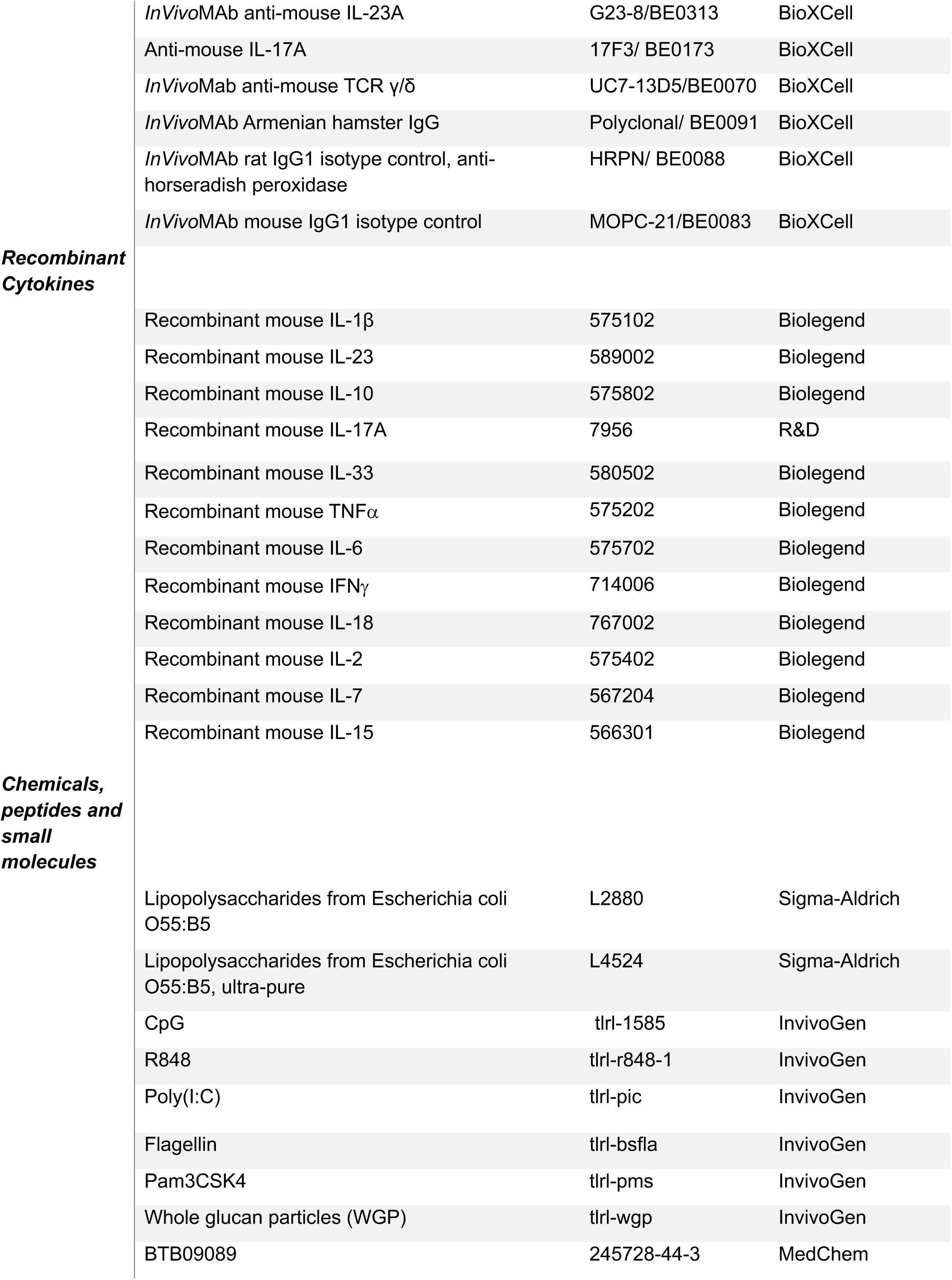
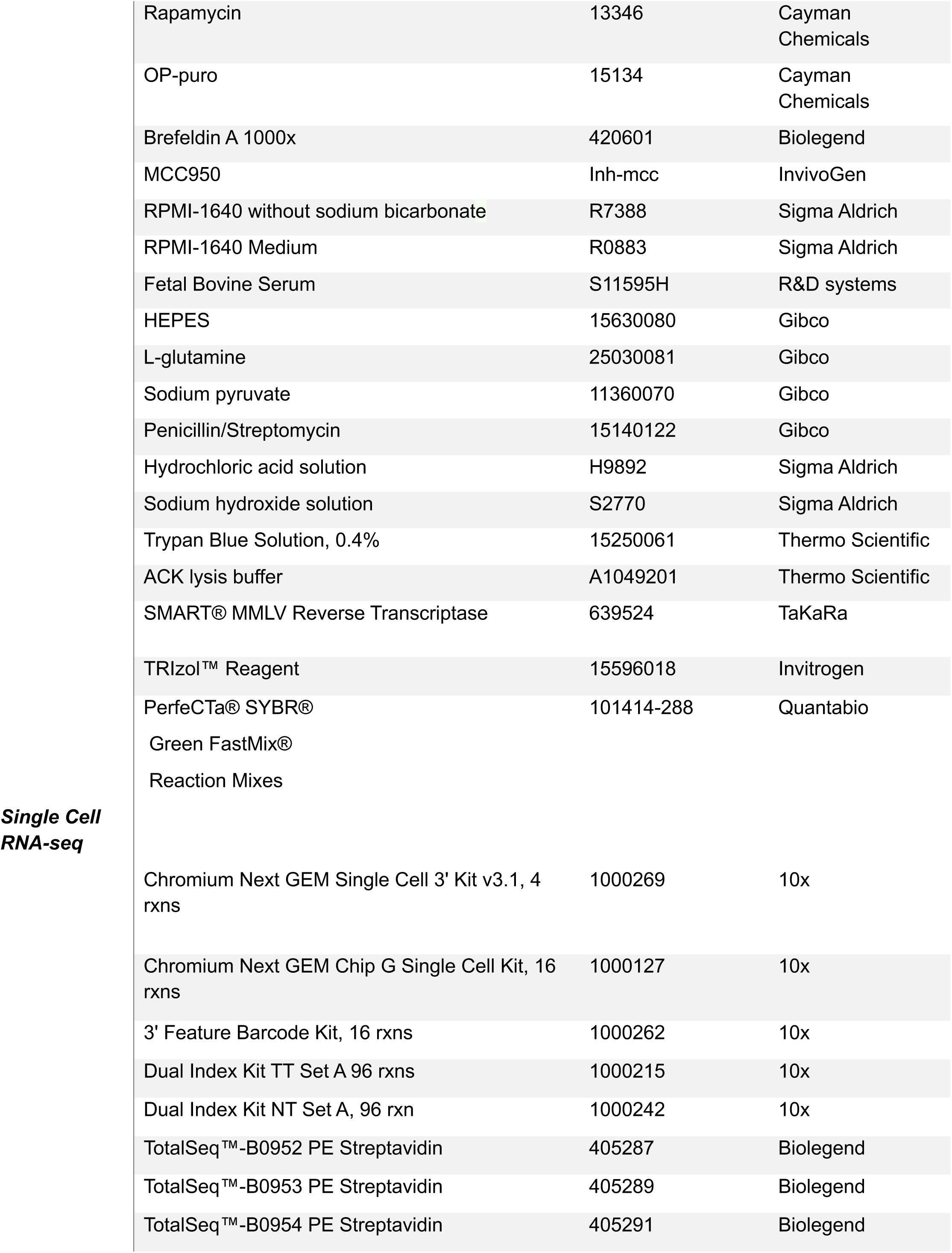
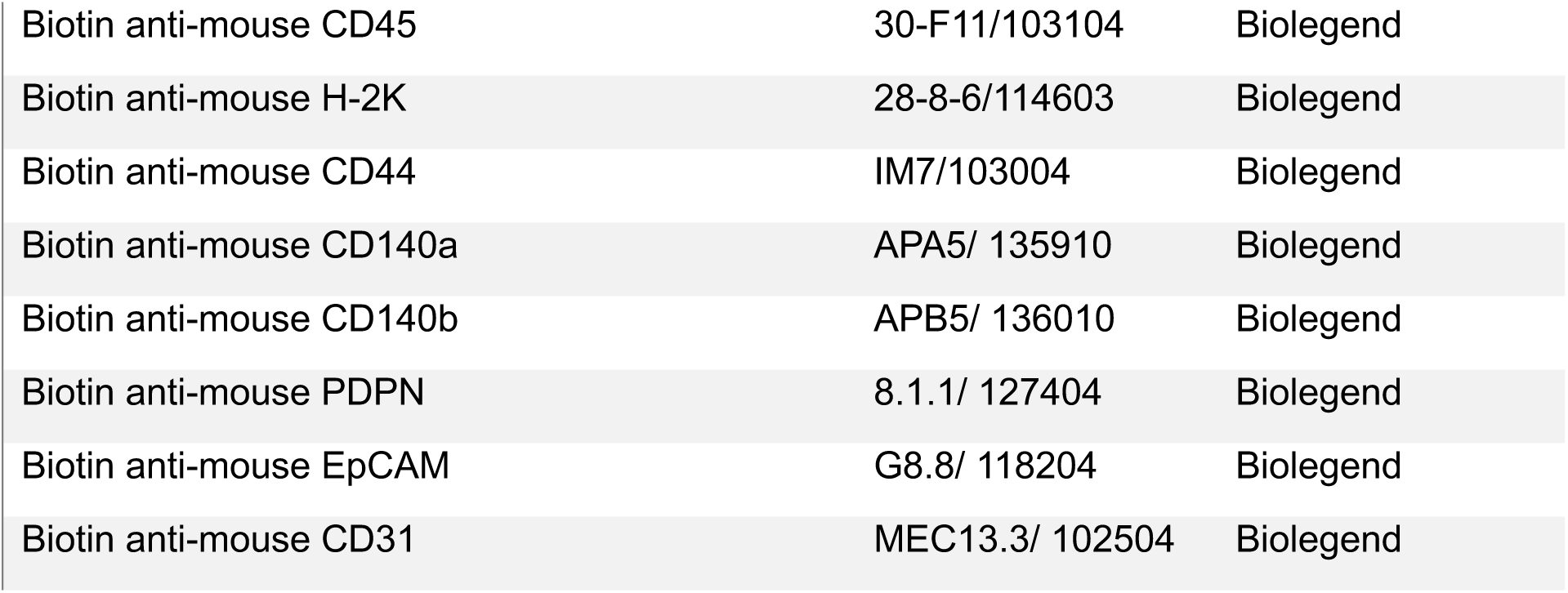
Key resources table.

**Table S2.**
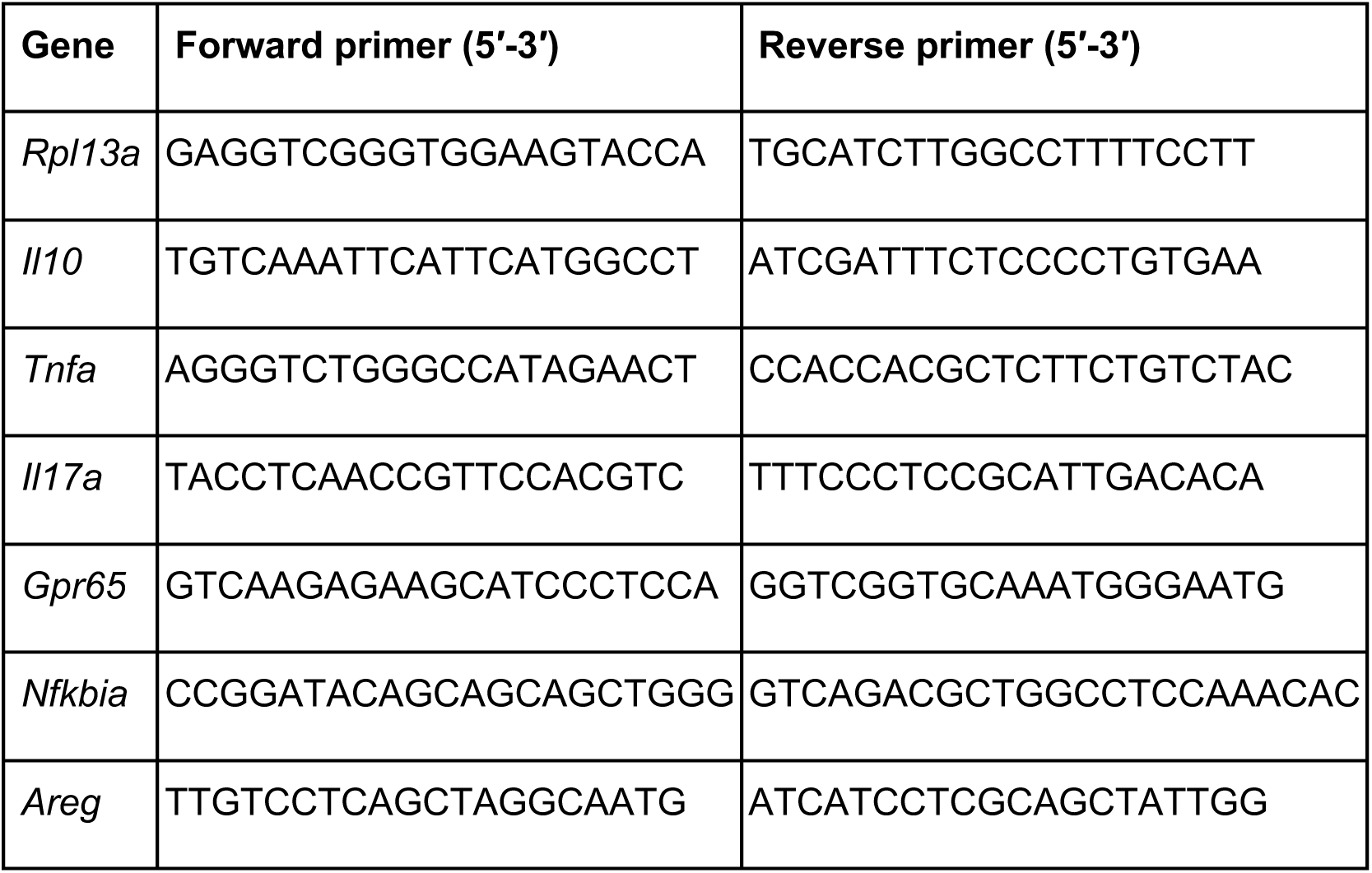
List of sequences for primers.

